# Unveiling molecular recognition mechanisms in *de novo* designed beta-barrels

**DOI:** 10.64898/2026.12.16.774607

**Authors:** Ekaterina Pyatova, Luciano A. Abriata, Stephen Buckley, Kelvin Lau, Bruno E. Correia

## Abstract

Natural and engineered peptide-binding proteins typically recognize their ligands through solvent-exposed interfaces. Here, we computationally designed soluble β-barrels that encapsulate α-helical, extended and β-hairpin peptide motifs within their structural core. Crystallographic characterization confirmed the designed architectures. Upon removal of the internal peptide motifs, the resulting apo barrels retained substantial secondary structure and specifically recognized their cognate peptides in trans. Detailed biophysical characterization revealed that peptide recognition by a conformationally heterogeneous apo barrel proceeds through the formation of a peptide-bound intermediate, followed by hour-scale conformational maturation into a highly stable complex. Encapsulation-mediated recognition was further exploited to drive transcriptional activation in mammalian cells and engineer a tripartite assembly system enabling concentration-dependent proximity induction through short peptide tags. Together, these findings establish peptide encapsulation as a designable mode of molecular recognition and demonstrate how coupling ligand binding to conformational ordering can enable programmable protein interactions.

## Introduction

The β-barrel fold is formed by a β-sheet that wraps into a cylindric shape through backbone hydrogen bonding between the first and last β-strands ^1^. Found in both soluble and membrane proteins, natural β-barrels span a broad structural space, encompassing architectures with exposed, partially enclosed and fully enclosed binding sites (Fig. 1A). The up-and-down β-barrel is a common fold among hydrophobic small-molecule-binding proteins. Their internal core forms a solvent-shielded environment that can accommodate diverse ligands, including retinoids, fatty acids, and other hydrophobic metabolites, with specificity encoded by the chemical composition and geometry of the barrel interior ^2^.

**Figure 1.**
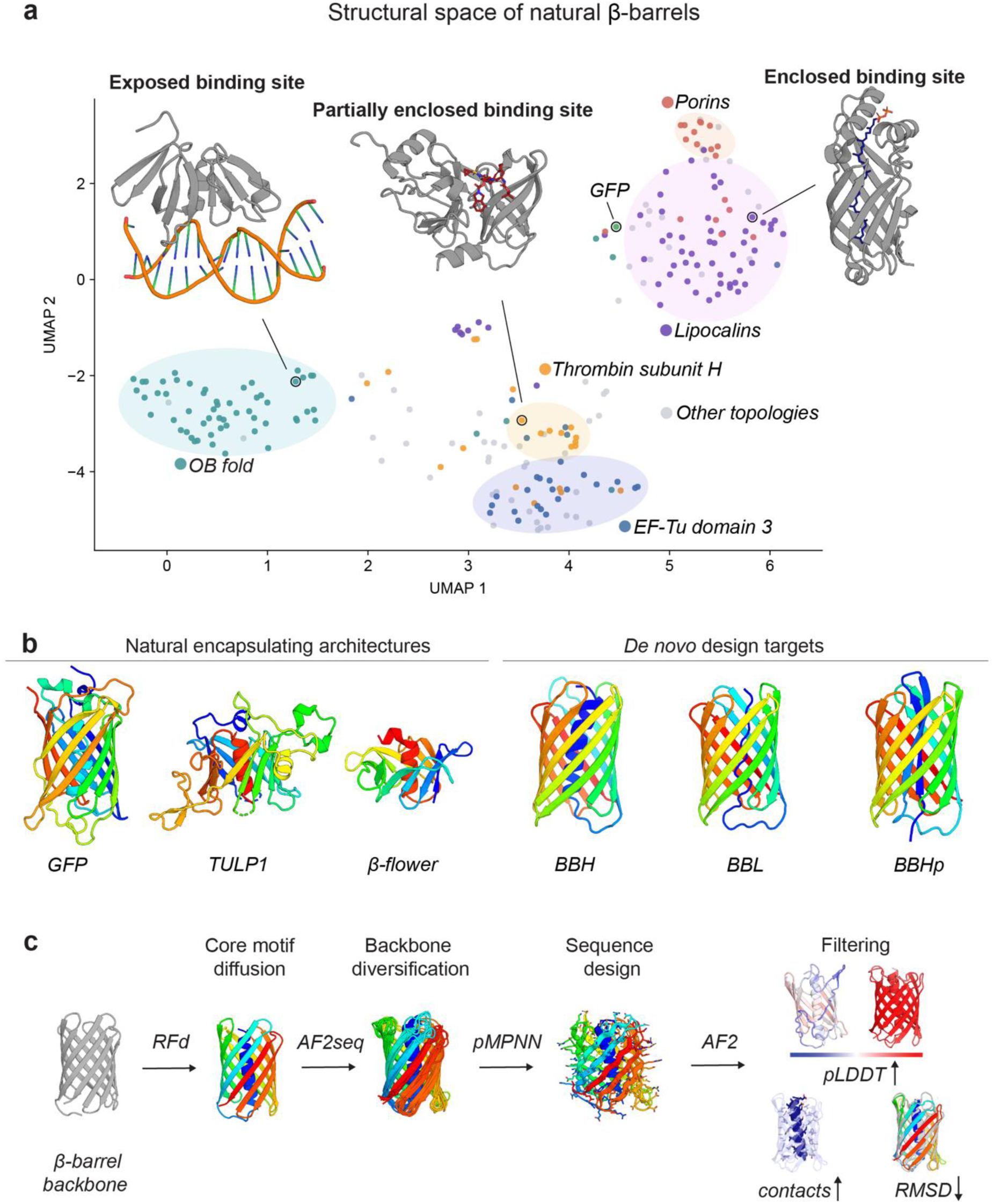
Motivation and design strategy for engineering peptide elements enclosed within soluble β-barrels. **a**, Structural space of natural β-barrels. UMAP projection of pairwise Foldseek structural distances among 244 CATH β-barrel domains, sampled as one representative per homologous superfamily. Points are colored post hoc according to selected CATH topologies; all other topologies are shown in grey. Shaded regions highlight topology-enriched neighborhoods. Representative structures illustrate exposed (3BS1), partially enclosed (3SU0), and enclosed (2X32) binding sites; GFP (2C9J) is additionally indicated. **b,** Natural β-barrels enclosing polypeptide elements – GFP (PDB 1GLF), TULP1 (PDB 2FIM) and a β-flower protein – inspired three de novo design target classes: barrels containing an α-helix (BBH), an extended peptide (BBL) or a β-hairpin (BBHp). Structures are coloured from the N to the C terminus using a blue-to-red gradient. **c,** Computational design workflow. Starting from a natural β-barrel backbone, N-terminally fused internal elements are generated within the barrel by diffusion, followed by backbone diversification and sequence design. Designs were filtered for high predicted confidence (pLDDT), extensive contacts between the barrel and enclosed element, and low backbone RMSD between the designed and predicted structures.

Beyond small-molecule binding, natural β-barrels can also host protein structural elements within their core. For example, phospholipid scramblases, the C-terminal domain of tubby-like proteins ^3^ and β-flower domains ^4^ contain central predominantly hydrophobic α-helices embedded within the barrel interior. Similarly, in green fluorescent protein (GFP), an internal α-helix is threaded through the barrel, creating a solvent-shielded environment required for chromophore maturation ^5^ (Fig. 1B). Together, these examples illustrate a broader architectural principle: β-barrels naturally generate enclosed compartments capable of sequestering both ligands and protein segments.

Most natural ^6^ and designed ^7,8,9^ peptide-binding proteins, as well as protein–protein interactions involving soluble globular proteins ^10^, rely on solvent-exposed grooves, clefts, pockets, or extended surface interfaces. In contrast, β-barrels offer the possibility of molecular recognition through encapsulation, where an enclosed cavity provides extensive desolvation and three-dimensional shape complementarity. Such architectures could enable the sequestration of ligands, peptides, and protein segments, stabilization of otherwise transient secondary structures, and the creation of protected microenvironments for molecular recognition and catalysis.

In the context of β-barrel encapsulation, the recognition interface is relocated from the protein surface to the structural core of the fold, allowing the ligand to contribute directly to core packing. In the absence of the ligand, the β-barrel may therefore adopt a folded yet loosely packed conformation. Indeed, early de novo protein design efforts demonstrated that nonspecific hydrophobic interactions can drive protein compaction without defining a unique tertiary structure, giving rise to molten globule-like states ^11^. Such states are characterized by native-like secondary structure and overall compaction yet lack the precise side-chain packing characteristic of native proteins ^12,13^. Importantly, the absence of well-defined tertiary packing does not necessarily preclude specific molecular recognition ^14^.

Molecular recognition in protein-protein interactions (PPIs) is increasingly understood in terms of conformational ensembles rather than single static protein structures ^15,16^. Ligand binding can occur through selection of a pre-existing conformation, induction of conformational changes after the initial encounter, or a combination of both. Conformational selection and induced fit are therefore increasingly viewed as complementary, rather than mutually exclusive, mechanisms of molecular recognition ^15,16,17,18,19^. Calcium-loaded calmodulin, for example, transiently samples conformations resembling peptide-bound states, which are proposed to facilitate initial recognition through conformational selection, followed by binding partner-specific induced-fit rearrangements ^20^.

The structural changes accompanying molecular recognition can extend beyond local rearrangements to global conformational ordering, as demonstrated by an engineered monomeric chorismate mutase that adopts a molten globule state in the absence of ligand but acquires well-defined tertiary packing upon binding a transition-state analogue. Despite its molten globule character, the engineered enzyme retains wild-type catalytic turnover with only a threefold reduction in catalytic efficiency ^21^.

Recent advances in de novo protein design have enabled the generation of diverse β-barrel architectures. Dou et al. established key principles for soluble β-barrel design, demonstrating that local deviations from ideal β-sheet geometry, including glycine kinks and β-bulges, facilitate barrel closure and enable the construction of tailored ligand-binding cavities ^22^. These principles were subsequently extended to transmembrane β-barrels, enabling the design of functional nanopores with diverse diameters and cross-sectional geometries ^23,24^. More recently, the integration of deep learning with blueprint-based and parametric design approaches has substantially expanded the accessible structural diversity of β-barrels, reducing the need to explicitly specify local structural features ^25,26^. Despite these advances, the design of soluble β-barrels capable of accommodating peptide ligands within their core remains largely unexplored.

Here, we combine machine learning–based design with experimental validation to generate *de novo* β-barrels that encapsulate protein segments within their core. By separating the core peptide motifs from the encapsulating barrels, we show that these architectures specifically recognize their cognate peptide ligands. We further show that molecular recognition can proceed through the formation of a peptide-bound intermediate followed by slow conformational ordering of the barrel. Together, these results establish that soluble *de novo* β-barrels can support molecular recognition within their hydrophobic interior by design, revealing new modes of protein interactions for engineering programmable biomolecular systems.

## Results

### Computational design of barrels with encapsulated core motifs

Building on the diversity of natural β-barrels, we set out to determine whether soluble β-barrels could be engineered to enclose peptide motifs within their cores. Although some natural β-barrels enclose polypeptide segments, examples in which a discrete peptide element is structurally integrated within the barrel interior remain limited (Fig. 1B). The geometric constraints governing such architectures, their designability, and their functional potential therefore remain largely unexplored.

As a starting scaffold, we repurposed the β-barrel domain of a 10-stranded bacterial outer-membrane receptor. Native extracellular loops were replaced with short G4S or SDG linkers connecting adjacent strand termini, yielding a compact barrel backbone with a central cavity. To fill this cavity, we extended the N terminus by 17–50 residues using RFdiffusion ^27^ and biased generation toward compact conformations that promoted burial of the extended N-terminus within the barrel. Three topological templates were selected as backbone prototypes, containing internal elements in helical (BBH), linear (BBL), or β-hairpin (BBHp) conformations (Fig. 1B).

To explore a larger structure–sequence space, we used a backpropagation method in AlphaFold2 (AF2) ^28,29^, generating ensembles of structurally similar backbone variants. The resulting backbones were subjected to Amber relaxation prior to sequence design using soluble pMPNN ^30^. Designed sequences were subsequently repredicted with AF2 ^28^ in single-sequence mode and filtered for experimental characterization .

In total, 25 designs were selected for experimental characterization based on backbone Cα root-mean-square deviation (RMSD), model confidence (pLDDT) and structural inspection of the interface between the internal N-terminal element and the barrel. For BBH designs, selection favoured well-packed interfaces, whereas for the BBL and BBHp series, hydrogen bonds between the barrel and the internalized element were quantified (Fig. 1C, Supplementary Fig. 1).

Foldseek searches against AFDB50 yielded maximum TM-scores of 0.699–0.799, with a mean sequence identity of 5.5%. For 20 of the 25 designs, the closest structural matches were proteins annotated as outer membrane β-barrels ^31^.

### Biophysical characterization of the *de novo* β-barrels with caged core motifs

Of the 25 designs, 18 expressed in *E. coli* in soluble form, were monomeric by SEC–MALS, and displayed CD spectra characteristic of β-sheet-rich proteins with a minimum near 215 nm. Success rates varied across the three architectures, with 6 of 6 BBH, 7 of 10 BBL, and 5 of 9 BBHp designs meeting these criteria. Most designs retained substantial β-sheet features in CD spectra at 90 °C, indicating high thermal stability (Fig. 2A-C and Supplementary Fig.2-4).

**Figure 2.**
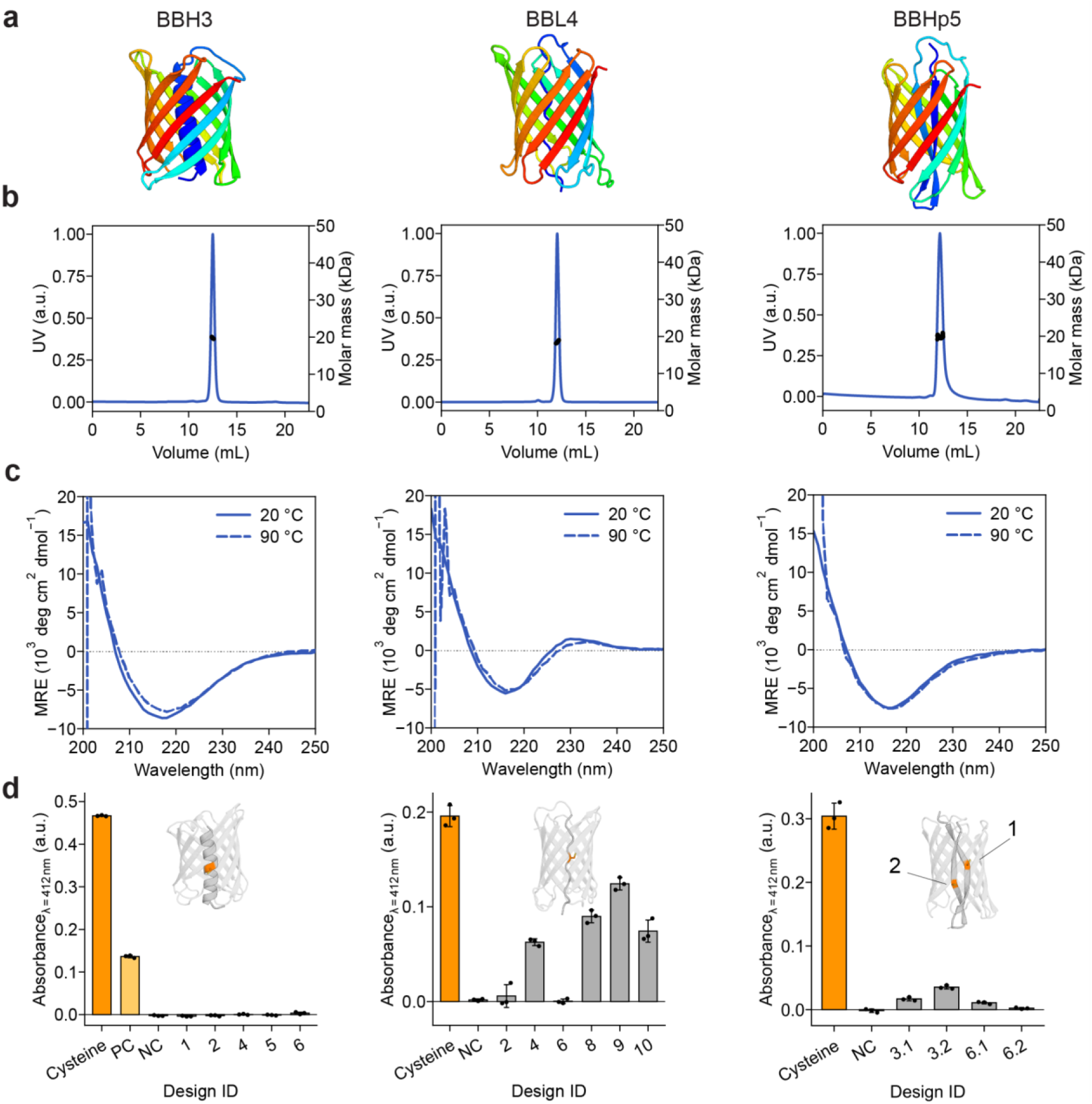
Experimental validation of de novo β-barrels with encapsulated core motifs. **a**, AF2 models of three different topologies BBH3, BBL4 and BBHp5, coloured from the N to the C terminus using a blue-to-red gradient. **b,** SEC–MALS profiles of the three designs. The measured molecular weights are consistent with monomeric species. **c,** Far-UV circular dichroism (CD) spectra recorded at 20 °C (solid lines) and 90 °C (dashed lines). The spectra are characteristic of β-sheet-rich structures, with substantial β-sheet secondary structure retained at 90 °C. **d,** Thiol accessibility of cysteines positioned within the internal N-terminal elements of BBH (top), BBL (middle) and BBHp (bottom) designs, measured by Ellman’s assay. Structural insets show the tested cysteine positions in orange. For BBHp variants, the suffixes .1 and .2 denote the two cysteine positions indicated in the inset. Cysteine denotes the free-cysteine control; PC denotes a positive-control protein containing an exposed cysteine, and NC denotes a negative-control protein lacking cysteines. Several designs displayed little or no signal above the negative control, consistent with limited solvent accessibility of the internal cysteine within the barrel.

It remained unclear whether the internal motifs would be structurally integrated into the barrel core or disordered in solution. To assess whether the N-terminal core motifs were encapsulated within the barrel, single cysteines were introduced in the motifs, and their solvent accessibility was measured using Ellman’s assay ^32^. In this assay, accessible cysteine thiols react with 5,5′-dithiobis(2-nitrobenzoic acid) (DTNB), releasing a chromophore that can be quantified by absorbance at 412 nm. Multiple tested designs exhibited low or no thiol accessibility, consistent with burial of the core element within the enclosed barrel cavity. Other designs displayed measurable thiol accessibility, suggesting partial or complete solvent exposure of the internal element (Fig. 2D).

Next, we determined crystal structures of BBH3 and BBHp7, both of which closely matched their respective design models. The Cα RMSDs between the crystal structures and design models were 1.2 Å for BBH3 and 3.0 Å for BBHp7 (2.2 Å over residues 1–165 of one subunit).

In BBH3, the internal helix adopted a packing arrangement nearly identical to that predicted by AF2, forming extensive hydrophobic contacts with the outer barrel. Most helix and helix-facing side chains closely reproduced the conformations observed in the design model (Fig. 3A,B), with a local side-chain heavy-atom RMSD of 0.74 Å, comparable in magnitude to reported AF2 prediction errors for protein core side chains ^33^.

**Figure 3.**
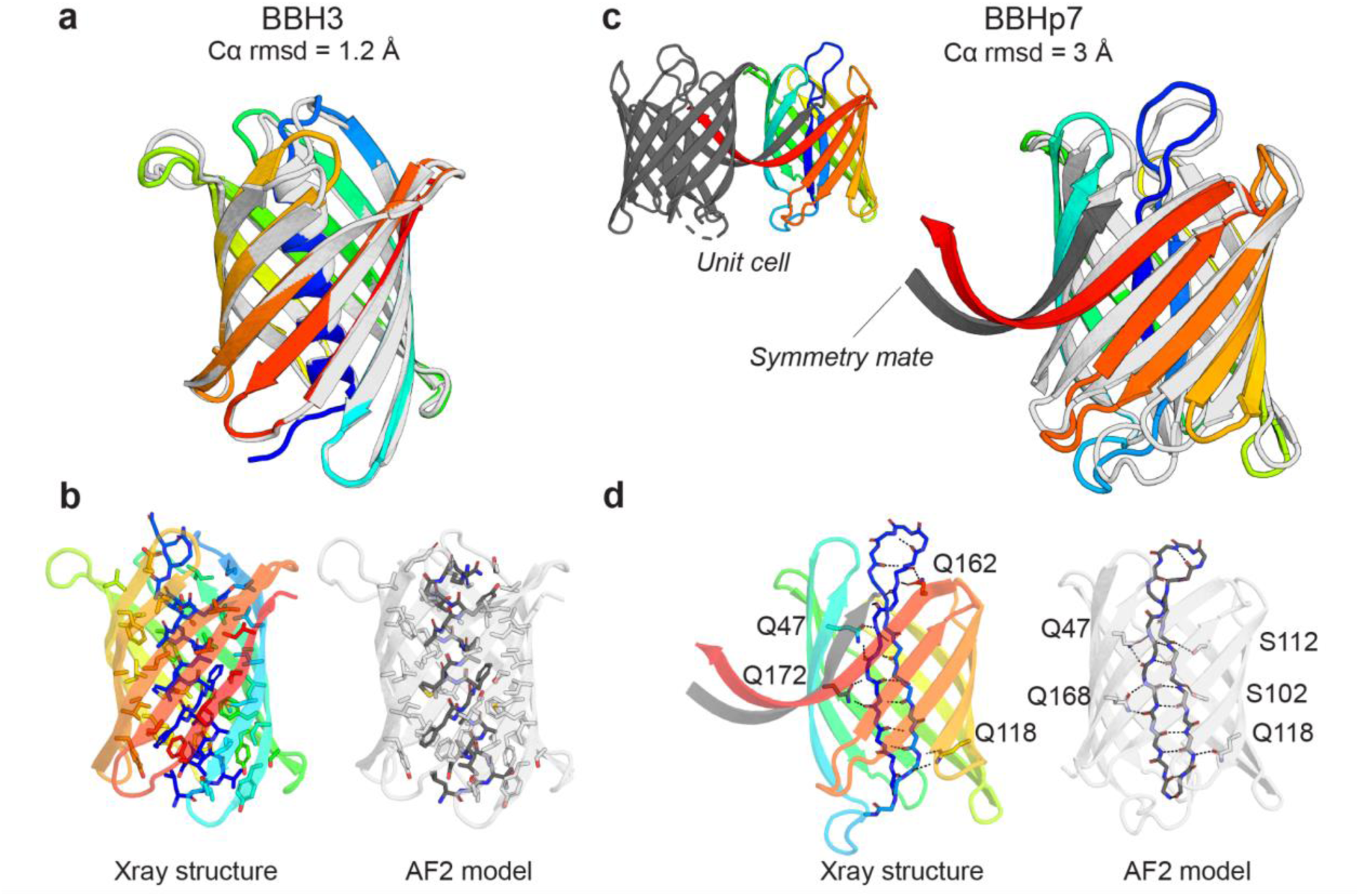
Structural characterization of de novo β-barrels enclosing internal peptide elements. **a**, Crystal structure of BBH3 (rainbow) superimposed on the corresponding AF2 model (grey). The experimentally determined structure closely matches the design model (Cα RMSD = 1.2 Å). **b,** Close-up views of the BBH3 helix–barrel interface in the crystal structure (left) and AF2 model (right). The internal helix adopts the designed packing arrangement within the barrel. **c,** Crystal structure of BBHp7 (rainbow) superimposed on the corresponding AF2 model (grey). Partial β-strand swapping occurs in the crystal lattice, with the C-terminal strand complementing the β-sheet of a symmetry-related molecule. The inset shows the resulting crystal packing. The Cα RMSD for one subunit is 3.0 Å over the full length and 2.2 Å over residues 1–165. **d,** Close-up views of the BBHp7 hairpin–barrel interface in the crystal structure (left) and AF2 model (right). Most of the designed hydrogen-bonding interactions between the barrel and the enclosed β-hairpin are retained despite the strand-swapped arrangement.

In the BBHp7 crystal lattice, partial β-strand swapping was observed, the C-terminal strand partially detached from its parent barrel and complemented the β-sheet of a symmetry mate, effectively increasing the strand number of the recipient barrel. BBHp7 behaves as a monomer in solution according to SEC-MALS (Supplementary Fig. 3) analysis and therefore we reason that the dimeric state observed in the X-ray structure is likely the result of an artifact of the crystallisation process. Despite this rearrangement, the hydrogen-bonding network between the barrel and the internalized hairpin remained largely preserved. The β-hairpin retained extensive backbone hydrogen bonding with the surrounding β-sheet, despite rearrangement of several designed side-chain interactions. The designed Q47 and Q118 contacts were preserved, satisfying hairpin backbone polar groups that would otherwise remain unsatisfied, whereas the interaction mediated by Q168 in the design model was replaced in the crystal structure by Q172 from the swapped strand of the symmetry mate (Fig. 3C,D).

### Molecular recognition through peptide encapsulation

Having designed a diversity of encapsulated motifs within β-barrels, we next asked whether the same interactions could support molecular recognition *in trans* between separately expressed barrel and peptide motif partners.

We first examined the expression and stability of the corresponding apo barrels. Most BBH^apo^ (4/6) and BBL^apo^ (5/7), and some BBHp^apo^ (2/5) were expressed and soluble. SEC–MALS indicated that all four BBH^apo^ variants and three of the five soluble BBL^apo^ variants were monomeric, whereas the remaining two BBL^apo^ and both BBHp^apo^ variants formed higher-order oligomers (Supplementary Fig. 3). The soluble variants exhibited a characteristic CD minimum near 215 nm, consistent with β-sheet-rich structures, and 9 out of 11 retained β-sheet-rich spectra at 90 °C. BBH^apo^ spectra showed minimal changes upon heating, whereas BBL^apo^ and BBHp^apo^ variants displayed larger, although generally modest, changes in ellipticity (Fig. 4A, Supplementary Fig. 4).

**Figure 4.**
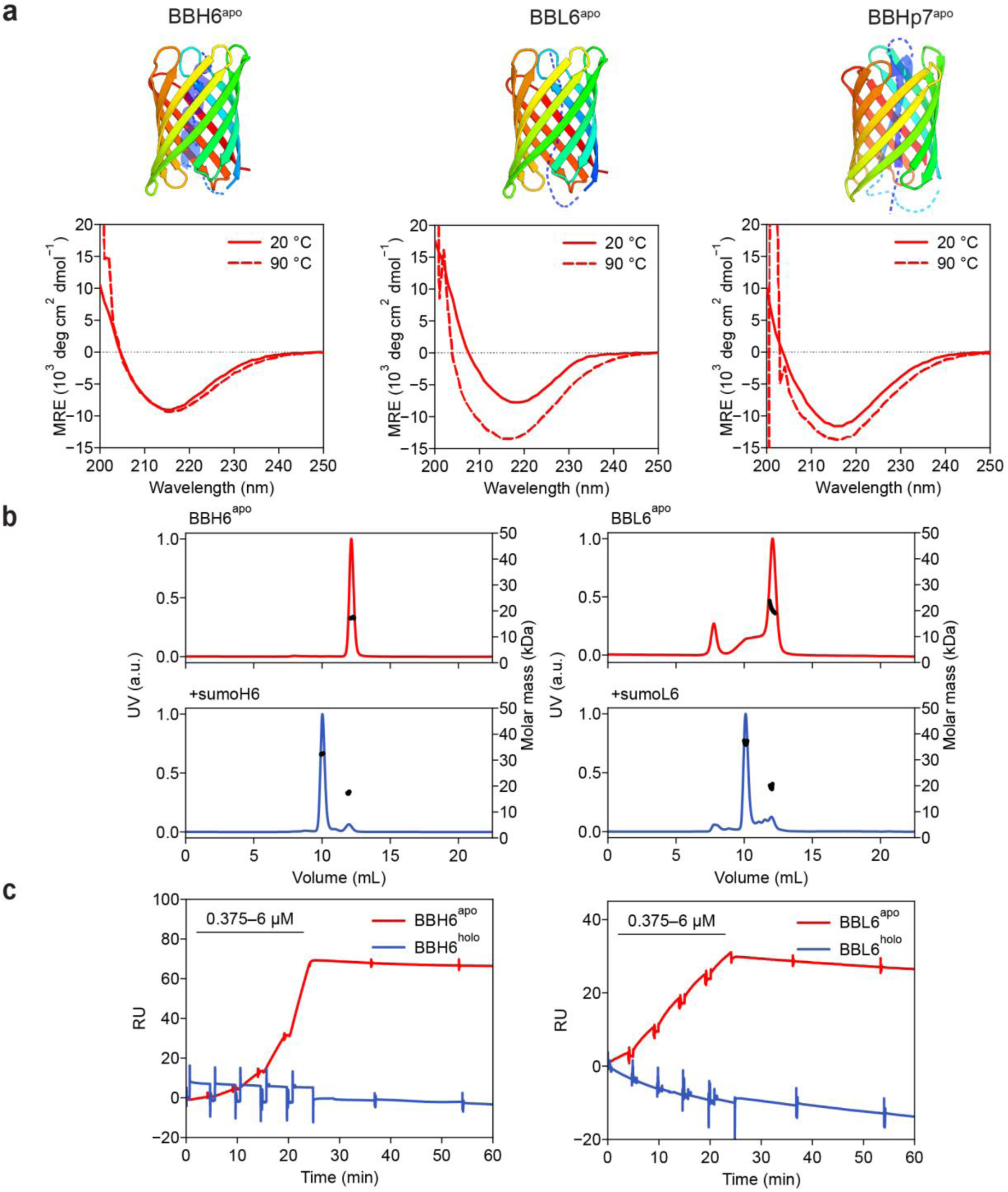
Apo β-barrels bind cognate peptides in trans. **a**, AF2 models and far-UV circular dichroism (CD) spectra of BBH6^apo^, BBL6^apo^ and BBHp7^apo^ recorded at 20°C (solid lines) and 90 °C (dashed lines). All three apo barrels retain characteristic β-sheet spectral features at 90 °C. **b,** SEC–MALS profiles of purified BBH6^apo^ and BBL6^apo^ alone (red) and following incubation with their cognate sumo–peptide fusions, sumoH6 and sumoL6, respectively (blue). Peptide addition generates earlier-eluting species with measured molecular weights consistent with barrel–peptide heterocomplex. **c,** SPR measurements of cognate peptide binding to the apo (red) and corresponding genetically fused holo (blue) barrel variants over an analyte concentration range of 0.375–6 μM. The apo barrels exhibit concentration-dependent binding with little dissociation over the measured timescale, whereas the holo barrels show no detectable binding, consistent with peptide recognition requiring an unoccupied barrel interior.

Notably, even designs exhibiting measurable thiol accessibility in Ellman’s assays displayed greater temperature-induced changes in CD spectra and/or increased propensity for higher-order oligomerization in the apo state than their peptide-containing counterparts. Thus, despite detectable thiol accessibility, the internal peptide appeared to contribute to barrel stabilization (Fig. 2D).

The core peptides from the barrel were expressed as SUMO fusions to facilitate soluble production. Using SEC–MALS, we identified two peptide–barrel pairs that formed well-resolved species with molecular masses consistent with those of the expected heterocomplexes. These pairs were selected for further characterization. Binding specificity was further assessed using non-cognate barrel–peptide pairs and an alanine-to-arginine substitution in the central region of the H6 peptide, intended to disrupt packing within the hydrophobic barrel interior. Both controls impaired complex formation with BBH6^apo^ (Supplementary Fig. 6).

Selected binding pairs were further characterized by surface plasmon resonance (SPR). SPR measurements revealed concentration-dependent association and minimal dissociation over a >30 min dissociation phase, consistent with formation of highly stable complexes. In contrast, the corresponding genetically fused holo barrel constructs showed no detectable binding to the peptide ligands (Fig. 4C), indicating that peptide recognition occurs through the internal binding site. For BBH6^apo^, the negligible dissociation and strong model dependence of the fitted kinetic parameters precluded reliable determination of K_d_. Both 1:1 and two-state binding models yielded comparable apparent K_d_ values of approximately 40 nM for BBL6^apo^. However, these estimates should be interpreted with caution due to signal drift, potential mass transport limitations and limited dissociation during the measurement.

### Investigating the mechanism of binding of the core peptide to the apo-barrel

Due to its robust expression and stable complex formation, we selected BBH6^apo^-sumoH6 pair for further characterization of the binding mechanism by NMR spectroscopy. The ^1^H,^15^N HSQC spectrum of ^15^N-labelled BBH6^apo^ displayed well-dispersed resonances indicative of a folded structure; however, extensive peak broadening (average ^1^H linewidths of 95 to 100 Hz in two independent samples at 308K) indicated conformational exchange in the microsecond-to-millisecond timescale ^34^. Samples of ^15^N-labelled BBH6^apo^ preincubated with unlabelled cognate peptide fusion sumoH6 displayed sharper resonances in NMR spectra (30-35 Hz), implying that at least part of the μs-ms conformational dynamics disappears upon peptide binding (Fig. 5A). Molecular dynamics simulations likewise indicated greater conformational flexibility in the apo barrel than in the genetically fused holo construct (Fig. 5B). GdnCl-induced denaturation of the apo and N-terminally fused holo BBH6 constructs revealed an apparent difference in unfolding free energy of 18.2 kcal mol^-1^ (21.7 versus 3.6 kcal mol^-1^), accompanied by a markedly steeper unfolding transition (m = 5.07 versus 1.56 kcal mol^-1^ M^-1^), consistent with stabilization and conformational ordering mediated by the internal peptide ^35,36^ (Supplementary Fig. 7). The apparent stabilization (18.2 kcal mol^-1^) is comparable in magnitude to the binding free energy of femtomolar-affinity interactions. Together, these observations and our previous CD measurements suggest that BBH6^apo^ adopts a molten-globule-like state that is conformationally dynamic in solution and becomes ordered and stabilized through interactions with its cognate peptide.

**Figure 5.**
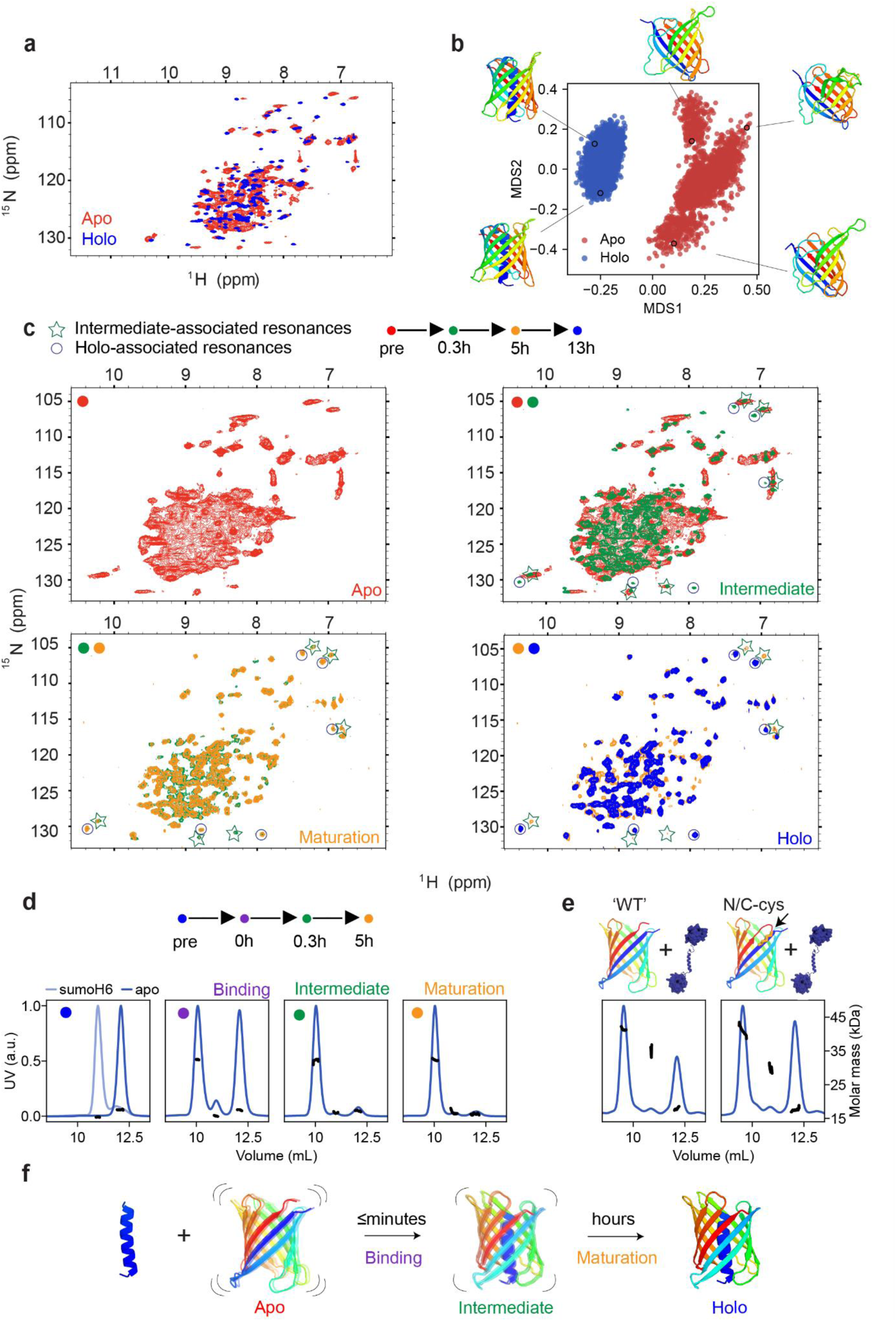
Conformational dynamics and mechanism of peptide recognition by BBH6^apo^. **a**, Overlay of ^1^H–^15^N HSQC spectra of ^15^N-labelled BBH6^apo^ (red) and peptide-bound BBH6 (blue). The apo barrel exhibits broadened and overlapping resonances despite chemical-shift dispersion consistent with a folded structure. Peptide binding produces sharper, better-resolved resonances, consistent with a more conformationally restricted bound state. **b,** Multidimensional-scaling (MDS) projection of MD simulations of the apo (red) and genetically fused holo (blue) constructs. The apo barrel samples a broader conformational space than the holo state; representative structures from different regions of the projection are shown. **c,** Time-series ^1^H–^15^N HSQC spectra following addition of unlabelled sumoH6 to ^15^N-labelled BBH6^apo^, shown before peptide addition (pre) and at 0.3, 5 and 13 h after mixing. An early intermediate spectral state is followed by a gradual transition over several hours toward the final bound-state spectrum, consistent with slow conformational maturation after peptide capture. Green stars and blue circles indicate selected intermediate-associated and holo-associated resonance positions, respectively. **d,** Time-series SEC–MALS analysis following mixing of BBH6^apo^ with sumoH6, shown before mixing (pre), immediately after mixing (0 h), and after 0.3 and 5 h incubation. The chromatograms show the progressive evolution of the protein–peptide mixture over time, providing an orthogonal readout of the slow binding process observed by NMR. **e,** SEC–MALS analysis of sumoH6ub binding to the parental (“WT”) barrel and a disulfide-crosslinked variant restricting opening of the N/C-terminal seam following overnight incubation. Complex formation was observed for both proteins, arguing against a strict requirement for opening of the N/C-terminal seam for peptide association. **f,** Proposed mechanism of peptide recognition involving rapid association followed by slow conformational maturation into the mature peptide-bound state.

To monitor peptide binding and the accompanying conformational changes, we recorded a time-series of ^1^H,^15^N HSQC spectra of ^15^N-labelled BBH6^apo^ following the titration of unlabelled sumoH6 peptide. At the earliest time point, approximately 18 min after mixing, a more conformationally restricted intermediate state was observed which displayed substantially sharper resonances, with average linewidths of 30-35 Hz at 308 K, consistent with rapid formation of a more conformationally restricted intermediate state (Fig. 5C and Supplementary Fig. 8B). SEC–MALS performed immediately after mixing independently detected a species with a molecular weight consistent with the BBH6^apo^–sumoH6 complex, confirming that peptide association had already occurred at this stage (Fig. 5D). Over the following 13 hours, the HSQC spectrum gradually evolved toward a final state characterized by sharper and better-resolved resonances matching those observed for the complex formed by preincubation. These experiments indicate formation of a first complex on a timescale faster than minutes, followed by a very slow rearrangement of the barrel towards its final state (Fig. 5F).

When ^15^N-labelled BBH6^apo^ was incubated with sumoH6 bearing an alanine-to-arginine substitution, no spectral progression beyond the initial peak sharpening was observed (Supplementary Fig. 8A,B), and only partial complex formation was detected by SEC–MALS, consistent with the markedly reduced SPR response relative to unmodified sumoH6 (Supplementary Fig. 6C,D).

We next sought to investigate how the peptide accessed the barrel core. One possibility is end-on threading, whereby either peptide terminus enters through one of the open ends of the barrel. To sterically restrict this route, H6 was fused between SUMO and ubiquitin domains, generating the sumoH6ub construct, and incubated with BBH6^apo^. Complex formation was nevertheless observed, arguing that end-on threading may not be the only possibility for peptide binding to the core of the protein. We then monitored this interaction by NMR using ^15^N-labelled BBH6^apo^ and sumoH6ub. Although initial peak sharpening was observed shortly after mixing, subsequent spectral evolution towards the mature bound state was substantially slower, with approximately 50% progression towards the mature state after three days (Supplementary Fig. 8C). SEC–MALS analysis at this time point revealed incomplete complex formation, with no evidence of pronounced degradation (Supplementary Fig. 8D). Together, these observations suggest that steric restriction of both peptide termini does not preclude extensive conformational reorganization of BBH6^apo^ but limits the extent of complex formation and delays conformational maturation.

Next, we tested whether sumoH6ub entry requires transient barrel opening by introducing a disulfide bond between the N- and C-terminal strands. The mutant retained the ability to form complexes with sumoH6ub (Fig. 5E). Given the local loss of β-strand structure observed in simulations, we also introduced a disulfide bond between strands 3 and 4, which likewise did not substantially reduce complex formation (Supplementary Fig. 9D). Disulfide-bond formation was confirmed by mass spectrometry (Supplementary Fig. 9A–C). Together, these results argue against a strict requirement for opening between the tested strand pairs but do not exclude alternative modes of barrel opening.

Together, these results support a two-step recognition mechanism in which initial peptide association leads to the formation of a peptide-bound intermediate, followed by slow conformational maturation of the barrel. Steric restriction of both peptide termini did not prevent initial association but reduced the extent of complex formation and delayed subsequent conformational maturation. Constraining separation between selected β-strands did not abolish peptide binding. Although these findings argue against obligatory end-on threading or entry through the tested strand interfaces, the precise route of peptide entry and the binding-competent conformation within the heterogeneous apo ensemble remain unresolved.

### β-barrel–peptide recognition in cellular systems

We next asked whether the engineered β-barrel system could be reconstituted in living cells. To assess barrel–peptide association in a cellular context, H6 and BBH6^apo^ were fused to complementary fragments of a split luciferase construct (NanoLuc ^37^) and expressed in HEK293T cells. As a specificity control, one, two, or three helix residues were substituted with arginine. The parental pair produced a 51-fold higher luminescence signal than the single-R mutant and 315-fold and 1230-fold higher signals than the double- and triple-R mutants, respectively, demonstrating sequence-specific intracellular assembly (Fig. 6A,B).

**Figure 6.**
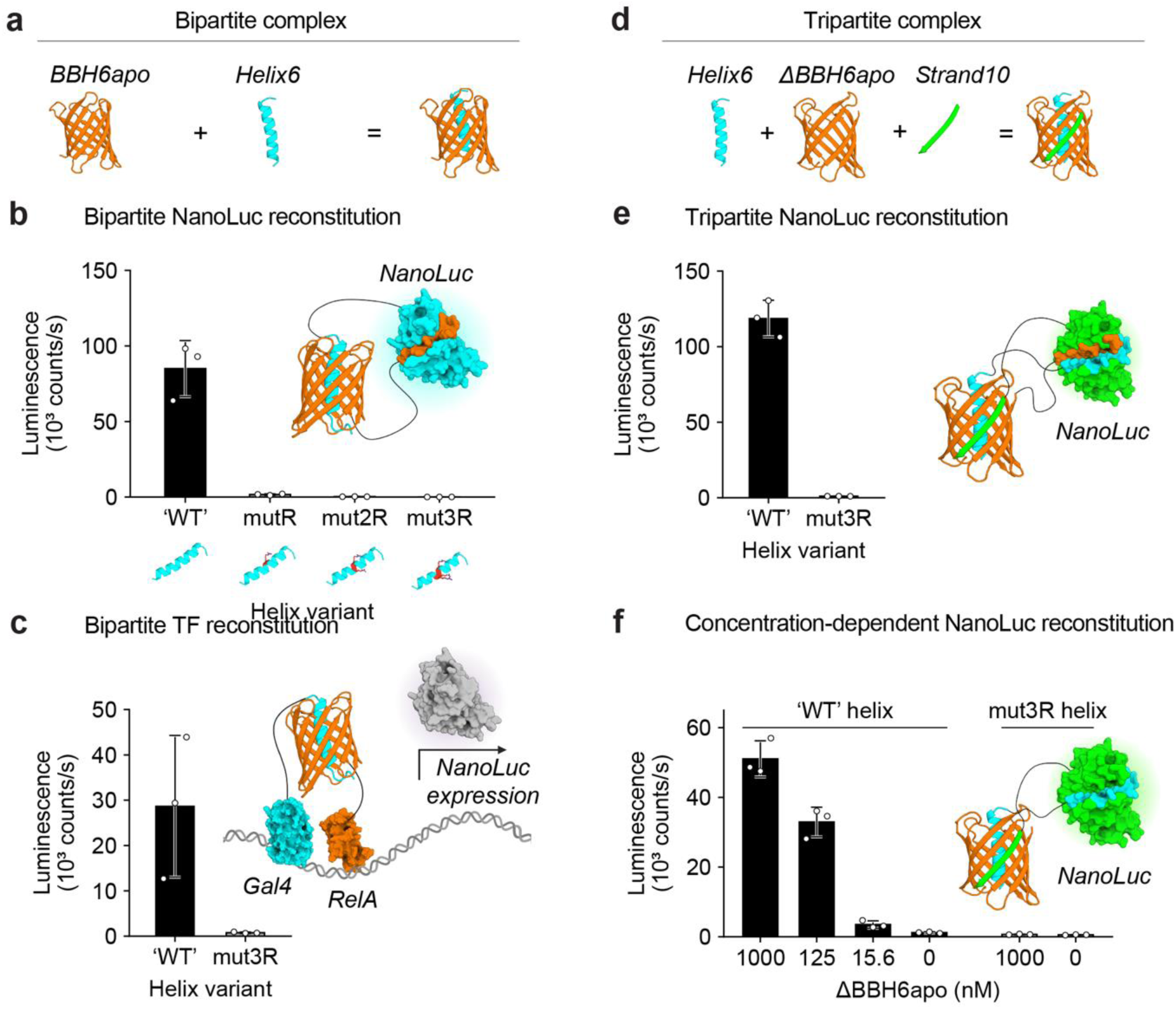
Cellular reconstitution and functional outputs of engineered BBH6 systems. **a**, Schematic representation of the bipartite complex formed by BBH6^apo^ and its cognate helical peptide, H6. **b,** Interaction between H6 and BBH6^apo^ in HEK293T cells measured by split NanoLuc complementation. The parental (WT) pair produces robust luminescence, whereas progressive arginine substitutions in H6 reduce the signal. **c**, Transcription factor reconstitution by BBH6^apo^ and H6 fused to the RelA transactivation and Gal4 DNA-binding domains, respectively. The parental pair activates a Gal4-responsive NanoLuc reporter, whereas the triple-arginine H6 mutant shows minimal activity. **d,** Schematic representation of the tripartite complex formed by the truncated barrel ΔBBH6 ^apo^, its C-terminal β-strand (strand 10) and H6. **e,** Tripartite complex formation in HEK293T cells measured using a three-part split NanoLuc reporter. Co-expression of the parental components produces robust luminescence, whereas the triple-arginine H6 mutant markedly reduces the signal. **f**, Concentration-dependent NanoLuc reconstitution using secreted H6 and strand 10 fused to complementary NanoLuc fragments. Addition of purified ΔBBH6 ^apo^ produces a concentration-dependent luminescence signal with parental H6 but not with the triple-arginine mutant, consistent with simultaneous binding of H6 and strand 10. Schematics were created with BioRender.com.

To determine whether barrel–helix association could drive functional output, H6 and BBH6^apo^ were fused to the Gal4 DNA-binding domain and RelA activation domain, respectively, thereby reconstituting a synthetic transcription factor upon binding. The resulting complex activated expression of a secreted NanoLuc reporter under the control of a Gal4-responsive promoter. The parental pair elicited a 38-fold greater transcriptional response than the triple-R mutant control, indicating that the interaction is sufficient to drive downstream gene expression (Fig. 6C).

Despite the utility of bipartite-split systems, we sought to engineer the next level of complexity through a tripartite split system by separating the terminal β-strand from the barrel scaffold. The truncated barrel ΔBBH6^apo^, strand 10, and H6 were fused to fragments of a three-part split luciferase. Co-expression of all three components produced luminescence levels 117-fold higher than the triple-R helix control, consistent with ternary complex reconstitution in cells (Fig. 6D,E).

To further dissect the assembly pathway, strand 10 association with ΔBBH6^apo^ was examined using a two-part split NanoLuc assay in the presence or absence of H6. Robust signal was observed regardless of whether H6 or its triple-R mutant was present, suggesting that strand complementation occurs independently of helix binding (Supplementary Fig. 10A).

Finally, to test whether ΔBBH6^apo^ can serve as proximity-inducing moiety, strand 10 and H6 were fused to complementary fragments of NanoLuc and expressed as secreted proteins in mammalian cells. Addition of purified ΔBBH6^apo^ to the conditioned medium produced a concentration-dependent increase in luminescence, whereas no response was observed with the triple-R helix mutant. These results are consistent with assembly of the tri-partite complex and demonstrate extracellular reconstitution of the engineered β-barrel system (Fig. 6F). Binding of the ΔBBH6^apo^ to sumoH6 in absence of strand 10 was confirmed on SPR (Supplementary Fig. 10B).

## Discussion

Here, we designed and characterized protein architectures that enable a mode of molecular recognition distinct from conventional surface-mediated binding. Whereas most natural and engineered peptide-binding proteins rely on exposed grooves, pockets, or extended interfaces, the β-barrels described here recognize peptides by encapsulating them within an enclosed cavity. Structural analysis confirmed the intended architectures, while biochemical and cellular assays showed that cognate barrel–peptide interactions can be reconstituted in trans and coupled to functional outputs in cells. Detailed analysis of the BBH6^apo^–H6 pair further revealed a multistep recognition process involving the formation of a peptide-bound intermediate, followed by hour-scale conformational maturation into a complex exhibiting minimal dissociation over the experimentally accessible timescale.

BBH6^apo^ remained compact and β-sheet-rich, but its NMR spectrum indicated substantial conformational heterogeneity. Peptide addition produced rapid peak sharpening followed by progressive chemical-shift changes over several hours, ultimately yielding a better-resolved spectrum characteristic of a more conformationally restricted state.

The absence of detectable resonances characteristic of the mature peptide-bound holo state in the apo spectrum, together with the formation of a peptide-associated intermediate that undergoes slow conformational maturation, argues against a mechanism based solely on the selection and stabilization of a pre-existing mature conformation. We therefore propose a multistep recognition mechanism combining features of conformational selection and induced fit ^16,19^. Initial recognition may involve a binding-competent conformation within the heterogeneous apo ensemble, followed by peptide-associated reorganization into the mature complex. The alanine-to-arginine substitution within H6 substantially reduced complex formation and abolished detectable conformational maturation, highlighting its sequence dependence. Collectively, the entry perturbations suggest substantial conformational plasticity of BBH6^apo^ during peptide recognition, although neither the precise route of peptide entry nor the binding-competent apo conformation could be established.

A recently reported *de novo* peptide trap, C34, provides an informative comparison: its apo state undergoes conformational exchange that is quenched upon peptide binding, with the peptide occupying a central β-strand position within the designed β-sheet interface ^9^. While some of these peptide traps achieve high affinity and slow dissociation, their bound peptides remain solvent-accessible through an open cleft. By contrast, in the β-barrel complexes, the peptide is enclosed within the barrel interior and surrounded by the β-barrel. This encapsulation mechanism may also provide the means for highly specific PPIs due to the extensive network of interactions that mediate the molecular recognition event and therefore a promising platform for the design of specific labelling reagents for instance for intrinsically disordered regions which remain difficult to target.

The topological constraint imposed by encapsulation may itself contribute to tight binding, particularly by suppressing dissociation. The slow maturation and exceptionally limited dissociation of the barrel–peptide complexes may be attractive for synthetic-biology applications requiring long-lived assembly states and other applications that may benefit from the absence of dissociation such as those that forge covalent bonds ^38^. Encapsulation-based recognition remained functional in mammalian cells and could be coupled to transcriptional activation and proximity-dependent reporter reconstitution. In the tripartite configuration, the interaction elements attached to the proteins of interest are short peptide tags, minimizing their genetic footprint and facilitating their incorporation into fusion constructs.

More broadly, coupling ligand occupancy to barrel stability creates opportunities for engineering allosteric regulation ^39^, in which ligand binding stabilizes the active functional state of the switch. In analogy to anticalins ^40^, whose binding properties are encoded by loops surrounding an eight-stranded β-barrel, encapsulating β-barrels could ultimately combine surface recognition with internal occupancy. Such coupling could support ligand sequestration, conditional target binding, and controlled cargo release. Collectively, these results establish peptide encapsulation as a designable mode of molecular recognition and expand the functional repertoire of de novo β-barrel proteins.

## Methods

### Structural mapping of natural β-barrels

Structures were obtained from the CATH v4.4 S40 nonredundant dataset ^41^. Domains belonging to the mainly β class (CATH class 2), with lengths of 50–600 residues and reported resolutions no greater than 3 Å, were retained. One representative per homologous superfamily was selected based on resolution, with ties resolved by domain identifier, yielding 1,072 structures.

Pairwise structural similarities were calculated using Foldseek v10.941cd33 ^31^ in exhaustive all-versus-all mode with TM-align ^42^. Symmetric similarity scores were obtained by averaging query- and target-normalized TM-scores across both comparison directions. Structural distances were defined as one minus the resulting similarity score.

Of the 1,072 representative domains, 244 belonged to the β-barrel architecture (CATH 2.40), spanning 46 topologies. The corresponding structural distance matrix was embedded in two dimensions using UMAP ^43^, with 15 neighbors, a minimum distance of 0.10 and a random seed of 42. CATH topology annotations and selected representative structures were added after embedding for visualization.

### Backbone generation

Backbone templates were derived from the transmembrane β-barrel domain of Chlamydia abortus MOMP (UniProt P16567). Extracellular loops were replaced by short flexible linkers (Gly₄Ser or SerAspGly), preserving the native strand architecture. The modified sequences were structurally re-predicted using the AF3 server ^44^.

RFdiffusion ^27^ was used to generate N-terminal extensions of 17–50 residues while maintaining the fixed β-barrel scaffold. A radius-of-gyration guiding potential was applied to promote compact conformations and packing of the generated segment within the barrel lumen. The resulting backbones were manually inspected, and three architectures were selected based on the topology of the internal element: an α-helix (BBH), an extended peptide (BBL) and a β-hairpin (BBHp).

Selected backbones were further diversified by iterative sequence optimization through AF2seq, implemented in ColabDesign ^29,45^. Optimization comprised a three-stage design protocol followed by semigreedy refinement. For BBH and BBL, 100 optimization trajectories were generated per architecture, with distogram cross-entropy used to preserve backbone geometry during semigreedy refinement. For BBHp, 160 trajectories were generated using different weighting combinations of distogram cross-entropy, FAPE and pLDDT loss terms during semigreedy refinement. The resulting sequences were structurally re-predicted using AF2 in single-sequence mode with three recycles, with and without structural templates, followed by Amber relaxation. This yielded 200 backbone models each for BBH and BBL and 320 for BBHp. Detailed optimization parameters are provided in the accompanying computational notebooks.

### ProteinMPNN sequence design

Protein sequences were designed for the diversified backbones using the soluble version of ProteinMPNN ^30^. Five sequences were sampled per backbone, model checkpoint and backbone noise setting using a sampling temperature of 0.2 and checkpoints trained with Gaussian noise levels of 0.10, 0.20 and 0.30 Å. Additional backbone noise was varied from 0 to 0.7 Å for BBL and from 0 to 0.5 Å for BBHp in increments of 0.1 Å, while no additional noise was applied for BBH. Cysteine was excluded during sequence design.

Designed sequences were evaluated using AF2 in single-sequence mode without structural templates, using three recycles for BBL and BBHp and three or twelve recycles for BBH, depending on the ProteinMPNN checkpoint.

### Design filtering and selection

Designs were filtered using architecture-specific structural criteria based on AF2 prediction confidence, structural agreement with the corresponding backbone prototype and interactions between the internal peptide element and the β-barrel. Backbone RMSDs were calculated by least-squares superposition of Cα atoms using Biopython ^46^. Putative hydrogen bonds between the internal peptide and the barrel were assessed by structural inspection in PyMOL (Schrödinger, LLC).

BBH designs were filtered using global pLDDT > 90, helix pLDDT > 85 and backbone RMSD < 3 Å. BBL designs were filtered using global pLDDT > 85, peptide pLDDT > 75 and backbone RMSD < 3 Å. Selected BBL designs exhibited at least seven hydrogen bonds between the internal peptide and the barrel, except for BBL6, which exhibited four. BBHp designs were filtered using global pLDDT > 70, hairpin pLDDT > 80 and backbone RMSD < 3 Å.

Designs passing the computational filters were visually inspected in PyMOL to assess the integrity of the β-barrel architecture and the quality of packing between the internal peptide and the barrel wall. For BBL and BBHp, particular emphasis was placed on peptide–barrel hydrogen bonding. Based on these criteria, six BBH, ten BBL and nine BBHp designs were selected for experimental characterization.

### Protein expression and purification

Genes were synthesized by Twist Bioscience, cloned into the pET11 expression vector by Gibson assembly and transformed into *Escherichia coli* HB101 for plasmid amplification. Plasmids were purified using the GeneJET Plasmid Miniprep Kit and verified by Sanger sequencing (Microsynth).

Verified constructs were transformed into *E. coli* T7 Express cells. Overnight precultures grown in LB medium supplemented with ampicillin at 37 °C were used to inoculate expression cultures. Cultures were grown to an OD_600_ above 0.6, and protein expression was induced with 0.5 mM IPTG overnight at 18 °C.

Cells were harvested by centrifugation, resuspended in lysis buffer (50 mM Tris-HCl, pH 7.5, 500 mM NaCl, 5% glycerol, 1 mg mL⁻¹ lysozyme, 1 mM PMSF and 1 μg mL⁻¹ DNase I) and lysed using CelLytic B Cell Lysis Reagent for 1–1.5 h at 4 °C. Cell lysates were clarified by centrifugation at 14,000 × g for 20 min. Proteins were purified from the soluble fraction by Ni-NTA affinity chromatography, followed by size-exclusion chromatography on a HiLoad 16/600 Superdex 75 pg column equilibrated in PBS. Purified proteins were concentrated using Amicon Ultra centrifugal filters with a 3 kDa molecular weight cutoff, flash-frozen in liquid nitrogen and stored at −80 °C.

### Size-exclusion chromatography coupled to multi-angle light scattering

Size-exclusion chromatography coupled to multi-angle light scattering (SEC–MALS) was performed using a Superdex 75 10/300 GL column or, where indicated in the figure legends, a Superdex 200 Increase 10/300 GL column (GE Healthcare), equilibrated in PBS (pH 7.4). Chromatography was performed using a Chromeleon-controlled system (v7.2.10, Thermo Fisher Scientific) at a flow rate of 0.5 mL min⁻¹ and an injection volume of 100 μL. Individual proteins were analyzed at 1 mg mL⁻¹. UV absorbance at 280 nm, differential refractive index (dRI), and light-scattering signals (miniDAWN TREOS, Wyatt) were recorded, and molecular weights were calculated using ASTRA software (v6.1, Wyatt).

For binding experiments, proteins were mixed at equimolar concentrations in PBS to a final volume of 120 μL. Samples were incubated at 100 μM per binding partner for 24 h at room temperature (Fig. 4b and Supplementary Fig. 6a–c) or at 50 μM per binding partner overnight at 4 °C for binding experiments with sumoH6ub. Time-resolved binding experiments with BBH6^apo^ and sumoH6 (Fig. 5d) were performed at 100 μM per binding partner and 35 °C to match the NMR experimental conditions.

### Circular dichroism

Far-UV circular dichroism (CD) spectra were recorded using a Chirascan spectrometer (Applied Photophysics). Protein samples were prepared at 0.3 mg mL⁻¹ in PBS and analyzed in a quartz cuvette with a 1 mm path length. Spectra were recorded over a wavelength range of 200–250 nm at a scan rate of 20 nm min⁻¹ and a response time of 0.125 s. All spectra were corrected for buffer absorbance. Temperature-ramp CD experiments were performed by increasing the temperature from 20 to 90 °C at a rate of 2 °C min⁻¹.

For chemical denaturation experiments, protein samples at 0.3 mg mL⁻¹ were preincubated for 20 h at room temperature in PBS containing increasing concentrations of guanidine hydrochloride (GdnCl), with the final pH adjusted to 7.4. Unfolding was monitored by measuring buffer-corrected mean residue ellipticity at 215 nm. Denaturation curves were fitted using a two-state unfolding model with constant folded- and unfolded-state baselines by nonlinear least-squares optimization implemented in SciPy. Apparent unfolding free energies (ΔG°) were calculated as ΔG° = mCₘ, where m is the denaturant dependence of the unfolding free energy and Cₘ is the denaturation midpoint. Fits were performed assuming a temperature of 298.15 K. As equilibrium and reversibility were not established, the fitted thermodynamic parameters are reported as apparent values.

### Thiol accessibility assay

A single cysteine residue was introduced into the internal core motif, and the resulting proteins were expressed and purified as described above. Thiol accessibility was assessed using Ellman’s reagent (5,5′-dithiobis(2-nitrobenzoic acid), DTNB). L-cysteine and a protein containing a solvent-exposed cysteine served as positive controls, whereas a cysteine-free protein served as the negative control. Samples and controls were prepared at 250 μM. To assess total free thiol content, protein samples were preincubated for 30 min at room temperature in PBS containing 6 M guanidine hydrochloride and 1 mM EDTA, with the final pH adjusted to 8.0. Native and denatured samples (20 μL) were mixed with 230 μL of freshly prepared DTNB solution (0.2 mM in the corresponding reaction buffer) in a clear, flat-bottom 96-well plate. Samples were incubated for 5–15 min at room temperature, depending on the experiment, and absorbance at 412 nm was measured using a Tecan Spark plate reader. All measurements were corrected for buffer absorbance and performed in triplicate.

### Protein crystallization and structure determination

The BBH3 and BBHp7 designs were crystallized by sitting-drop vapor diffusion at 4 °C. BBH3 crystals were obtained in BCS CryoSuite II condition C11 containing 0.1 M calcium acetate hydrate, 0.1 M sodium cacodylate (pH 6.5), 10% (w/v) PEG 8000, and 10% (w/v) PEG 1000. BBHp7 crystals were obtained in BCS Screen condition SG1 F4 containing 1.0 M sodium citrate tribasic dihydrate and 0.1 M sodium cacodylate (pH 6.5).

Crystals were cryoprotected by soaking in 25% glycerol and flash-cooled in liquid nitrogen. Diffraction data for BBH3 were collected at the ID30A-1/MASSIF-1 beamline, whereas data for BBHp7 were collected at the ID30A-3/MASSIF-3 beamline of the European Synchrotron Radiation Facility (Grenoble, France) at 100 K. Data were processed using the autoPROC package ^47^. Phases were obtained by molecular replacement using AF2-predicted models as search models in Phaser ^48^. Atomic model refinement was performed using COOT ^49^ and Phenix.refine ^48^. The quality of the refined models was assessed using MolProbity^50^. Structural representations were prepared in PyMOL. Data collection and refinement statistics are listed in Supplementary Table 2. Structural agreement between the crystal structures and the corresponding design models was assessed by least-squares superposition of Cα atoms matched by global sequence alignment using the Bio.PDB.Superimposer class in Biopython ^46^. Side-chain conformations were compared following local superposition of individual residues using backbone N, Cα and C atoms ^51^. Side-chain heavy-atom RMSDs were calculated by pooling squared atomic deviations across selected residues, minimizing deviations over chemically equivalent atom permutations and excluding alanine and glycine.

### Surface plasmon resonance

Binding affinity measurements were performed on a Biacore 8K instrument (GE Healthcare; software v4.0.8.19879) using HBS-EP+ running buffer (10 mM HEPES, pH 7.4, 150 mM NaCl, 3 mM EDTA, and 0.05% (v/v) Surfactant P20; GE Healthcare). sumoH6, sumoL6 and sumoH6-AtoR were immobilized on CM5 sensor chips (GE Healthcare, #29104988) by standard amine coupling in 10 mM sodium acetate (pH 4.5) to levels ranging from approximately 300 to 1,500 response units (RU). Apo and holo BBH6 and BBL6 proteins were injected at increasing concentrations (0.375–6 µM) using a single-cycle kinetics protocol at a flow rate of 30 µL min⁻¹, with an association time of 240 s per concentration, 60 s of dissociation between consecutive injections, and a final dissociation phase of at least 2,500 s. The reported kinetic fits for BBL6^apo^ and BBH6^apo^ were obtained from sensorgrams recorded at ligand immobilization levels of 293 and 948 RU, respectively. For comparative binding measurements of BBH6apo to sumoH6 and sumoH6-AtoR, both ligands were immobilized at the same level (948 RU). Similarly, for comparative binding measurements of wild-type BBH6^apo^ and its disulfide-linked variants, ligand immobilization levels were closely matched (1,478–1,514 RU).

### NMR spectroscopy

All NMR experiments were performed on a Bruker spectrometer operating at a ^1^H frequency of 500.13 MHz and equipped with a 5 mm CPTCI ^1^H/^13^C/^15^N cryoprobe and an AVANCE NEO console. Unless otherwise stated, samples were prepared in PBS and experiments were conducted at 308 K. Spectra were acquired and processed using Bruker TopSpin 4 with standard pulse sequences and analyzed using NMRFAM-SPARKY ^52^ plus the WebNMR app of the PDB Manipulation Suite ^53^.

### Preparation of samples for NMR

Plasmids encoding BBH6^apo^ or sumoH6 were transformed into *E. coli* and plated on LB agar supplemented with 100 μg mL^−1^ ampicillin. A single colony was used to inoculate 3 mL LB medium containing ampicillin, and the culture was grown with shaking at 37 °C for several hours. One millilitre of this culture was used to inoculate 30 mL M9 minimal medium supplemented with 1g L^-1^ ^15^N-labelled ammonium chloride (NLM-467-5, Cambridge Isotope Laboratories) and 4 g L^-1^ glucose and grown overnight. The overnight culture was then transferred into 1 L of the same M9 medium and grown at 37 °C with shaking until the OD_600_ exceeded 0.6. Protein expression was induced with 0.5 mM IPTG, and cultures were incubated overnight at 18 °C. Proteins were purified as described above. Final protein concentrations for NMR experiments were approximately 100 μM or higher.

To prepare the bound complex, ^15^N-labelled BBH6^apo^ was incubated overnight at room temperature with unlabelled sumoH6. The complex was purified by size-exclusion chromatography on a Superdex 75 10/300 GL column equilibrated in PBS and concentrated to approximately 120 μM using 3 kDa Amicon Ultra centrifugal filters.

For real-time binding experiments, ^15^N-labelled BBH6^apo^ and unlabelled sumoH6 were mixed at equimolar concentrations (approximately 100 μM each), and data acquisition was initiated immediately after mixing.

### Molecular dynamics simulations

The starting structures of BBH6holo and BBH6apo were AF2 predictions. Simulation systems were prepared using CHARMM-GUI Solution Builder ^54^. A rectangular periodic water box was generated with a 10 Å solvent buffer surrounding the protein in all directions. K^+^ and Cl^−^ ions were added to neutralize the system and to achieve a final salt concentration of 0.15 M. Molecular dynamics simulations were performed using GROMACS (v2024.3) ^55^ with the CHARMM36m force field ^56^ and the TIP3P water model.

The systems were energy-minimized using the steepest-descent algorithm. Equilibration was performed for 125 ps at 308.15 K using a 1 fs integration time step with positional restraints applied to the protein backbone and side chains. Long-range electrostatic interactions were treated using the particle mesh Ewald method and van der Waals interactions were calculated using a 12 Å cutoff with a force-switch applied from 10 to 12 Å. Covalent bonds involving hydrogen atoms were constrained using the LINCS algorithm. Production simulations were performed under NPT conditions at 308.15 K and 1 bar using a 2 fs integration time step, the velocity-rescale thermostat and the C-rescale barostat.

### Conformational ensemble analysis

The initial predicted structures exhibited pore-like architectures that underwent structural compaction during the early stages of the simulations. To characterize conformational dynamics following this initial rearrangement, analyses were restricted to the 4–10 μs interval of each trajectory. For each system, 2,000 frames were uniformly sampled across this interval. Pairwise Cα RMSDs were calculated after least-squares superposition using MDAnalysis, considering the 145 corresponding barrel residues and excluding the internal peptide in the holo construct ^57^. The combined pairwise RMSD matrix for the apo and holo ensembles was projected into two dimensions using the scikit-learn implementation of metric multidimensional scaling (MDS) ^58^.

### Mammalian cell culture and transfection

Human embryonic kidney cells (HEK293T; Invitrogen, R70007) were cultured in Dulbecco’s modified Eagle medium (DMEM) supplemented with 10% (v/v) fetal bovine serum (FBS) and 1% (v/v) penicillin–streptomycin. Cells were authenticated by the provider (STR genotyping) and tested negative for mycoplasma contamination (qPCR). Cells were maintained at 37 °C in the atmosphere containing 5% CO₂ and passaged every two to three days upon reaching approximately 80% confluence. Cells were seeded into the inner 60 wells of clear 96-well cell culture plates (655-180, Greiner Bio-One), at 10,000 cells per well 24 hours prior to transfection. For transfection, 50 μL of a mixture containing 330 μL DMEM, 825–850 ng total DNA and 4.125 μg polyethyleneimine (PEI; Polysciences, 24765-1) was added to each well, as described previously ^59^. Each mixture was prepared for six wells, including a 10% excess.

Following overnight incubation (at least 12 h), the culture medium was replaced with fresh medium.

### Cellular split-NanoLuc assay

Plasmids encoding split-NanoLuc fusion proteins under the control of the CMV promoter were transiently transfected into HEK293T cells. Twenty-four hours after medium exchange, 5 μL of conditioned medium was transferred to a black 384-well plate (Corning 3820) and mixed with 5 μL of diluted Nano-Glo Luciferase Assay substrate (Promega, N1120). Following brief mixing, luminescence was measured on a Tecan Spark plate reader using a 1,000 ms integration time.

For bipartite NanoLuc reconstitution by proximity induction, conditioned medium was incubated with serial dilutions of purified ΔBBH6^apo^ prior to luminescence measurements.

### Cellular split-transcription factor assay

HEK293T cells were co-transfected with 100 ng of BBH6^apo^–RelA, 100 ng of either H6–Gal4 or H6-mut3R–Gal4, and 250 ng of a secreted NanoLuc reporter plasmid containing five Gal4 upstream activation sequences (UAS). Twenty-four hours after medium exchange, 5 μL of conditioned medium was transferred to a black 384-well plate (Corning 3820), mixed with 5 μL of diluted Nano-Glo Luciferase Assay substrate (Promega, N1120), and luminescence was measured on a Tecan Spark plate reader using a 1,000 ms integration time.

### Denaturing LC–MS analysis of cysteine mutants

Proteins were buffer-exchanged into 50 mM ammonium acetate using Amicon Ultra centrifugal filter units with a 3 kDa molecular weight cutoff (Millipore) and concentrated to 1 mg mL^-1^. Samples were then incubated overnight at room temperature in the absence or presence of 5 mM tris(2-carboxyethyl)phosphine (TCEP) prior to mass spectrometric analysis.

Samples were diluted 1:10 in Milli-Q water, and 2 μL was injected. Separation was performed on a Vanquish Horizon LC system (Thermo Fisher Scientific) using an ACQUITY UPLC Protein BEH C4 pre-column (2.1 × 5 mm, 1.7 μm, 300 Å; Waters) at a flow rate of 400 µL min-^1^ and a column temperature of 45 °C. The following gradient of solvent B was used: from 15 to 50 % within 2.5 min followed by column washing and re-equilibration steps. Solvent A was composed of MilliQ water with 0.1% formic acid, while solvent B consisted of acetonitrile with 0.1% formic acid. Eluting proteoforms were analyzed in positive polarity using Exploris 240 Orbitrap FT-MS instrument operated in the intact protein mode with Low Pressure option activated. Mass spectra were acquired as full scans in the range 700-4000 m/z at a resolution set to 120 000, RF Lens at 120 %, normalized AGC target of 300 %, maximum injection time of 200 ms, SID of 15 eV, while 10 microscans were averaged. The mass spectra were deconvolved using Biopharma Finder 5.3 (Thermo Scientific).

## Data availability

The atomic coordinates and structure factors have been deposited in the Protein Data Bank under accession codes 32TF (BBH3) and 32TG (BBHp7).

## Code availability

Custom scripts and notebooks used for computational protein design, design filtering, structural mapping and molecular dynamics analysis are available at https://github.com/katyapyatova/peptide-encapsulating-beta-barrels.

## Contributions

E.P. and B.E.C. formulated the research idea. E.P., B.E.C., L.A. and S.B. designed experiments. E.P. generated protein designs, purified proteins and performed experimental characterization. L.A.A. acquired and analyzed NMR data. E.P. and K.L. solved crystal structures. E.P. performed molecular dynamics simulations. S.B. performed cell-based assays. B.E.C. supervised the work and acquired core funding. E.P. and B.E.C. wrote the manuscript with input from all authors.

## Acknowledgements

We thank the PTPSP facility at EPFL for assistance with protein crystallization and X-ray diffraction data collection, SCITAS at EPFL for support of computational resources, and EPFL ISIC’s Mass Spectrometry facility for support with mass spectrometry experiments.

## Funding

This work was supported by the Swiss National Science Foundation as part of the NCCR Molecular Systems Engineering.

## Declaration of interests

The authors declare no competing interests.

## Notes

https://github.com/katyapyatova/peptide-encapsulating-beta-barrels

### Competing Interest Statement

The authors have declared no competing interest.

## References

1. Murzin, A. G., Lesk, A. M. & Chothia, C. Principles determining the structure of β-sheet barrels in proteins I. A theoretical analysis. J. Mol. Biol. 236, 1369–1381 (1994).

2. Lalonde, J. M., Bernlohr, D. A. & Banaszak, L. J. The up-and-down β-barrel proteins. FASEB J. 8, 1240–1247 (1994).

3. Bateman, A. et al. Phospholipid scramblases and Tubby-like proteins belong to a new superfamily of membrane tethered transcription factors. Bioinformatics 25, 159–162 (2009).

4. Durairaj, J. et al. Uncovering new families and folds in the natural protein universe. Nature 622, 646–653 (2023).

5. Reid, B. G. & Flynn, G. C. Chromophore Formation in Green Fluorescent Protein. Biochemistry 36, 6786–6791 (1997).

6. London, N., Movshovitz-Attias, D. & Schueler-Furman, O. The Structural Basis of Peptide-Protein Binding Strategies. Structure 18, 188–199 (2010).

7. Wu, K. et al. De novo design of modular peptide-binding proteins by superhelical matching. Nature 616, 581–589 (2023).

8. Vázquez Torres, S., et al. De novo design of high-affinity binders of bioactive helical peptides. Nature 626, 435–442 (2024).

9. Sahtoe, D. D. et al. Design of amyloidogenic peptide traps. Nat. Chem. Biol. 20, 981–990 (2024).

10. Conte, L. L., Chothia, C. & Janin, J. The atomic structure of protein-protein recognition sites. J. Mol. Biol. 285, 2177–2198 (1999).

11. Betz, S. F., Raleigh, D. P. & DeGrado, W. F. *De novo* protein design: from molten globules to native-like states. Curr. Opin. Struct. Biol. 3, 601–610 (1993).

12. Ohgushi, M. & Wada, A. ‘Molten-globule state’: a compact form of globular proteins with mobile side-chains. FEBS Lett. 164, 21–24 (1983).

13. Ptitsyn, O. B. Molten Globule and Protein Folding. in Advances in Protein Chemistry vol. 47 83– 229 (Elsevier, 1995).

14. Baldwin, R. L. & Rose, G. D. Molten globules, entropy-driven conformational change and protein folding. Curr. Opin. Struct. Biol. 23, 4–10 (2013).

15. Tsai, C. J., Kumar, S., Ma, B. & Nussinov, R. Folding funnels, binding funnels, and protein function. Protein Sci. A Publ. Protein Soc. 8, 1181–1190 (1999).

16. Boehr, D. D., Nussinov, R. & Wright, P. E. The role of dynamic conformational ensembles in biomolecular recognition. Nat. Chem. Biol. 5, 789–796 (2009).

17. Koshland, D. E. Application of a Theory of Enzyme Specificity to Protein Synthesis. Proc. Natl. Acad. Sci. 44, 98–104 (1958).

18. Changeux, J.-P. & Edelstein, S. Conformational selection or induced fit? 50 years of debate resolved. F1000 Biol. Rep. 3, 19 (2011).

19. Csermely, P., Palotai, R. & Nussinov, R. Induced fit, conformational selection and independent dynamic segments: an extended view of binding events. Trends Biochem. Sci. 35, 539–546 (2010).

20. Hoang, J. & Prosser, R. S. Conformational Selection and Functional Dynamics of Calmodulin: A 19F Nuclear Magnetic Resonance Study. Biochemistry 53, 5727–5736 (2014).

21. Vamvaca, K., Vögeli, B., Kast, P., Pervushin, K. & Hilvert, D. An enzymatic molten globule: Efficient coupling of folding and catalysis. Proc. Natl. Acad. Sci. 101, 12860–12864 (2004).

22. Dou, J. et al. De novo design of a fluorescence-activating β-barrel. Nature 561, 485–491 (2018).

23. Vorobieva, A. A. et al. De novo design of transmembrane β barrels. Science 371, eabc8182 (2021).

24. Berhanu, S. et al. Sculpting conducting nanopore size and shape through de novo protein design. Science 385, 282–288 (2024).

25. Kim, D. E., et al. De novo design of small beta barrel proteins. Proc. Natl. Acad. Sci. 120, e2207974120 (2023).

26. Kim, D. E.,et al. Parametrically guided design of beta barrels and transmembrane nanopores using deep learning. Proc. Natl. Acad. Sci. 122, e2425459122 (2025).

27. Watson, J. L. et al. De novo design of protein structure and function with RFdiffusion. Nature 620, 1089–1100 (2023).

28. Jumper, J. et al. Highly accurate protein structure prediction with AlphaFold. Nature 596, 583– 589 (2021).

29. Goverde, C. A., Wolf, B., Khakzad, H., Rosset, S. & Correia, B. E. De novo protein design by inversion of the ALPHAFOLD structure prediction network. Protein Sci. 32, e4653 (2023).

30. Dauparas, J. et al. Robust deep learning–based protein sequence design using ProteinMPNN. Science 378, 49–56 (2022).

31. van Kempen, M. et al. Fast and accurate protein structure search with Foldseek. Nat. Biotechnol. 42, 243–246 (2024).

32. Ellman, G. L. Tissue sulfhydryl groups. Arch. Biochem. Biophys. 82, 70–77 (1959).

33. Vangaru, S. & Bhattacharya, D. To pack or not to pack: revisiting protein side-chain packing in the post-AlphaFold era. Brief. Bioinform. 26, bbaf297 (2025).

34. Kleckner, I. R. & Foster, M. P. An introduction to NMR-based approaches for measuring protein dynamics. Biochim. Biophys. Acta BBA -Proteins Proteomics 1814, 942–968 (2011).

35. Schön, A., Brown, R. K., Hutchins, B. M. & Freire, E. Ligand binding analysis and screening by chemical denaturation shift. Anal. Biochem. 443, 52–57 (2013).

36. Myers, J. K., Nick Pace, C. & Martin Scholtz, J. Denaturant *m* values and heat capacity changes: Relation to changes in accessible surface areas of protein unfolding. Protein Sci. 4, 2138–2148 (1995).

37. Dixon, A. S., Kim, S. J., Baumgartner, B. K., Krippner, S. & Owen, S. C. A Tri-part Protein Complementation System Using Antibody-Small Peptide Fusions Enables Homogeneous Immunoassays. Sci. Rep. 7, 8186 (2017).

38. Zakeri, B. et al. Peptide tag forming a rapid covalent bond to a protein, through engineering a bacterial adhesin. Proc. Natl. Acad. Sci. 109, (2012).

39. Guo, Z. et al. Artificial allosteric protein switches with machine-learning-designed receptors. Nat. Biotechnol. 10.1038/s41587-026-03081-9 (2026) doi:10.1038/s41587-026-03081-9.

40. Zott, B. et al. β-amyloid monomer scavenging by an anticalin protein prevents neuronal hyperactivity in mouse models of Alzheimer’s Disease. Nat. Commun. 15, 5819 (2024).

41. Waman, V. P. et al. CATH v4.4: major expansion of CATH by experimental and predicted structural data. Nucleic Acids Res. 53, D348–D355 (2025).

42. Zhang, Y. & Skolnick, J. TM-align: a protein structure alignment algorithm based on the TM-score. Nucleic Acids Res. 33, 2302–2309 (2005).

43. McInnes, L., Healy, J. & Melville, J. UMAP: Uniform Manifold Approximation and Projection for Dimension Reduction. arXiv.org https://arxiv.org/abs/1802.03426v3 (2018).

44. Abramson, J. et al. Accurate structure prediction of biomolecular interactions with AlphaFold 3. Nature 630, 493–500 (2024).

45. Goverde, C. A. et al. Computational design of soluble and functional membrane protein analogues. Nature 631, 449–458 (2024).

46. Cock, P. J. A. et al. Biopython: freely available Python tools for computational molecular biology and bioinformatics. Bioinformatics 25, 1422–1423 (2009).

47. Vonrhein, C. et al. Data processing and analysis with the autoPROC toolbox. Acta Crystallogr. D Biol. Crystallogr. 67, 293–302 (2011).

48. Liebschner, D. et al. Macromolecular structure determination using X-rays, neutrons and electrons: recent developments in Phenix. Acta Crystallogr. Sect. D Struct. Biol. 75, 861–877 (2019).

49. Emsley, P., Lohkamp, B., Scott, W. G. & Cowtan, K. Features and development of *Coot*. *Acta Crystallogr*. D Biol. Crystallogr. 66, 486–501 (2010).

50. Williams, C. J. et al. MolProbity: More and better reference data for improved all-atom structure validation. Protein Sci. 27, 293–315 (2018).

51. Terwilliger, T. C. et al. AlphaFold predictions are valuable hypotheses and accelerate but do not replace experimental structure determination. Nat. Methods 21, 110–116 (2024).

52. Lee, W., Tonelli, M. & Markley, J. L. NMRFAM-SPARKY: enhanced software for biomolecular NMR spectroscopy. Bioinformatics 31, 1325–1327 (2015).

53. Joveneche, M. G., Gemis-Aebi, X. & Abriata, L. A. PDB Manipulation Suite (PDBMS): A browser-based toolkit for PDB file manipulation, molecule building and biophysical analysis, easily extendable via reasoning models. 10.26434/chemrxiv.15001752/v3 (2026) doi:10.26434/chemrxiv.15001752/v3.

54. Jo, S., Kim, T., Iyer, V. G. & Im, W. CHARMM-GUI: A web-based graphical user interface for CHARMM. J. Comput. Chem. 29, 1859–1865 (2008).

55. Abraham, M. J. et al. GROMACS: High performance molecular simulations through multi-level parallelism from laptops to supercomputers. SoftwareX 1–2, 19–25 (2015).

56. Huang, J. et al. CHARMM36m: an improved force field for folded and intrinsically disordered proteins. Nat. Methods 14, 71–73 (2017).

57. Michaud-Agrawal, N., Denning, E. J., Woolf, T. B. & Beckstein, O. MDAnalysis: A toolkit for the analysis of molecular dynamics simulations. J. Comput. Chem. 32, 2319–2327 (2011).

58. Pedregosa, F. et al. Scikit-learn: Machine Learning in Python. J. Mach. Learn. Res. 12, 2825– 2830 (2011).

59. Scheller, L. Synthetic Receptors for Sensing Soluble Molecules with Mammalian Cells. Methods Mol. Biol. 2312, 15–33 (2021).

