## Supplementary Information for "Unveiling molecular recognition mechanisms in *de novo* designed beta-barrels"

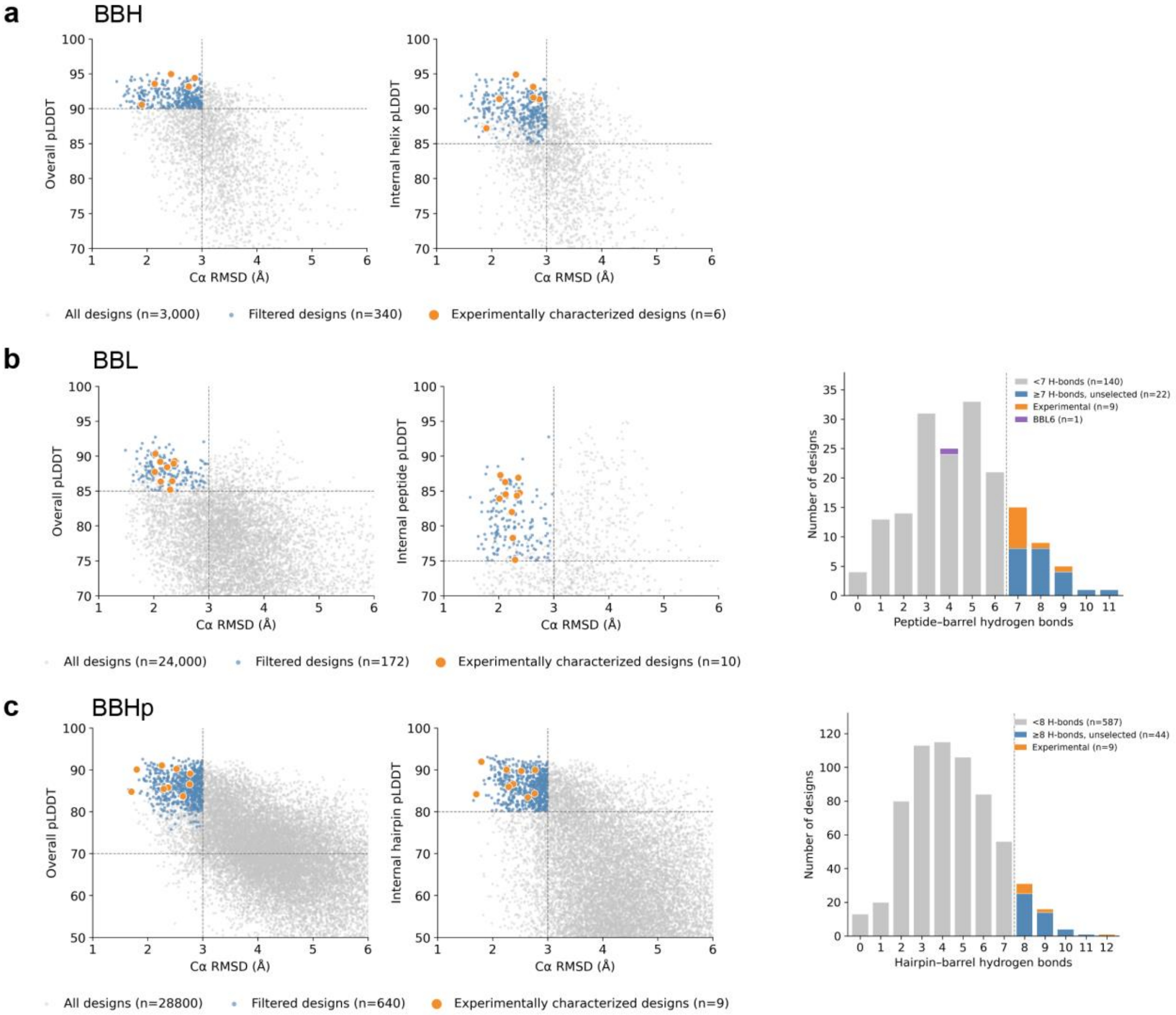


**Supplementary Figure 1 | Computational evaluation of designed β-barrels.**

***a–c,*** *Backbone Cα RMSD relative to the corresponding backbone prototype and predicted local distance difference test (pLDDT) scores following single-sequence AF2 prediction of BBH (a), BBL (b) and BBHp (c) designs. For BBL and BBHp designs, pLDDT scores are shown separately for the barrel backbone and the internal peptide element. Designs selected for experimental characterization are highlighted.*

**Supplementary table 1 | Amino acid sequences of designs.**

| Name | Protein sequence |
| --- | --- |
| BBH1 | MHHHHHHGSPTPEEIAFFVVGVLSAVLAAILSEQEKVPPEWQLEIDVVSGEKGLKLRINATLRYRREPQVVEADVELYDGDKVVRLRVRTKVEIKKEGNKAFVEAEAEDLDGRGLRLKIKLEIKKEGNTYEFEGEVYSYKLNEKHEVKGTAVVVDDETITGEAEVEGPFNLKFTFTLSTVAEQ |
| BBH2 | MHHHHHHGSKENVEIAASAMAILLGSLLPVRPDVKPGTRFEAEIKIKVEGEEDDVIEGKAEGEFLGPDEIKAEAKFKDSKTDEEIKVKAEARIVEERDGKTVVLVKAKSEGKNPLELEARTEVTKEPGVSRFRTELEVGGGKKVLRGEGTVREENGERLKLEFTIYGDKKVKIEADIRIPAEQ |
| BBH3 | MHHHHHHGSLSVADLAAFGFMLALAAYVARQRESREGLKLRIEMRITLEDGREYNIRIEAEVEIRDGNITKVESEFYSEETGKRYKSEGKFERLPGPPGTVRLRGELVYDSDGPRRFLLEGEFREEDGVLLGEAEIHDLNTGAVYRARIEAEELEDGRLLVRAEVRGPVNFRIESIITELAEQ |
| BBH4 | MHHHHHHGSMTDDELIAFITALTMALLMIFRKPDDAGKVYKLKVEAEIEDEKPRKIKMEATLTVVSPDHLELEGTADNGVDGEKIKVRGKARLLGRDGDEIEVTAEAEAFGNGKAVARLKAKAVKKGDEAKVEAEAVLETTGKKLKIKAEVKVLPGKGIEAEAEVTPGFKLKMKVEVIEEAEQ |
| BBH5 | MHHHHHHGSMSEIELASIAFAVLAAILLVLGEDLEEGHRLEAKMKIYDEKTGKKAETLWAEFEKLSPDRLRGRAVVVFEDDPKPIVIEVEARLLERRDGRAVVEVRVEVEGDPELTITLRAEITPEDGVLRVRATAYSEKTGEEIKIEAEAERVGDGKVRVRIDLKDERKTKAEALVELKAEQ |
| BBH6 | MHHHHHHGSMSKEEKLATILAAISSVIASQEDLNGNGVKVKWKVKATDKETGEVWELEGEALVEKKGNVVKLDGEVKVPGTDEILHFKVESELLSEENGVKKLHTKLVSYPPKEIEVEVDTTFTEKEGKTEVKGKIVNKETGEENEVTGEITYDGKGNYKAKLEISGALNAEIDLEIKVEAEQ |
| BBL1 | MDVDLLLPAIPYVPDDVNEEGEIKLKQTIKYDDPNNKEYTINATWHYDKDGVITLPSATVTKDGNETRKVQARLTPTKKEGNTRTYDLELLYLDKSPLRATGTIELTVTGNQITAKRTLYFPDTNTVYEFEDKYEFPGNNTAKITGKSLNNPYIEYTATFEYPGSGHHHHHHAEQ |
| BBL2 | MMKLIFPIIPVPLLPGAKVGDEFESKEVITYHEPLNKTIYAESKGVLKEGGVLEIEGEAKIEGDDKVIKFKAVQTPVGEENGELRYEVETVIEGPEEVRMREEWVFTRRGDRLDIRGTLHVEETGEVHELEGEMVITPEGPSEAVIRVRGPLDLTVRREFILPGSGHHHHHHAEQ |
| BBL3 | MEFPDLIFPHFFPPREEGEDLELEGEMEITVDVGGERVYRARFRQKVYDSERLEVEAELELPGTGETVRIRSRLTFVERTPEGELWEEEQVIEGLGRYEYHVEYRLRREGDVTYVEMTVKSPDPNREIEYRGEQRDVDGKKWEGEFEELSPTGTRIRGVAYPVGSGHHHHHHAEQ |
| BBL4 | MTLLPFPFIFPPLPEGIPEKTTLKGTVTVTDVATGEEVATFKVEATYYSDGTLKYKLTATYPDGSGTYTVTGTIKYEYAGGNKWKGTGEQKYDDPEKVTLKIESEAEYEGDRVTIRARAEAEGGGVVYEVDAEQLVDDGKRLEWEAEYRGPAELRARAVLEREGSGHHHHHHAEQ |
| BBL5 | MNYYLLFPLIPRLPDSVTEEGVIKGRQEITYDDPENTVFKMEYEVHFDSEGRATLTNADVEINGKKEVKIEEVRTPVEDKGNTRTYTIERRELTEEVRESTGEVVETVEGNTVYAKVTIYDKTLNKTYEYEIKFTYPGDNTITAEGKSLGEPYQTIRAEWELPGSGHHHHHHAEQ |
| BBL6 | MMEKLFALLLFPVLPGMKEGTKFKAKAVLETKDEKKTVIEAELEGEVKEGGKVVVRGKAKVKGEKEEVEFEQVITPVGEGDGKFRWEVETVVKYPKEIRATHVVTGEVDGDKVTFEVEVHLHETGETYHGRGEVVVTEDGLEKAVVHYEKPLDATLTITYEKKGSGHHHHHHAEQ |
| BBL7 | MDFYLIIPLFPVIPESAKEAGTVKGEQETTYDDEKNTTIKGNYTFTYDPNGNITLTSMDVEIGGKKKYNIKATITPVKDDGNKRTFTETLLYTDDVTREATGTIVVEKDGNTYTQDRVLEDKYLNKTYKFHFVETDPGNGTITIEGHSLGPPYMTMKARFELPGSGHHHHHHAEQ |
| BBL8 | MKYKFPLYPGFYFPEDTPPGKPVASEIEYKDLTTGEKPIVVKVKYTYEGNGKIKGKASYVDPKTKKTHTIDIEETQEWTDGKKATVTVKGYDKDRNEEWEFKGEWEKVDENRVEFTGEFKISGEEKPYKFEGEQVWKDEKTAEARWKVTTGPKIEIHAKYKVEGSGHHHHHHAEQ |

| | |
| --- | --- |
| BBL9 | MPLPVILVFGEHLLLPDGEEVRSETHVEVYSLPDNELVYEGTFEITYHPGGRATGSGEFTDAKTGERFGLEFEIEVTSRAGNTVEETATYHYSGDDPRTVKVEATLVFEDGVIHATATVHDTDYPEPIHAEGTLTPLEGNTWHYEVRYLSPVPMIQRMEGKLLGSGHHHHHHAEQ |
| BBL10 | MATPIVYVIPVPPPAGVPADARLRFEAKIVSKDDGNTVVSLSGEATWEGGRRLTLTFTGVNEKTKTPISGRAVVEFPAPENGVTRIVVTAEVTDGSPYRYTAEYEQTEEDGKWYTKGVITLEGSSVKPEEVTAEATWDGGKLTIKSTSTGASNQEIEQTYTFLGSGHHHHHHAEQ |
| BBHp1 | MAARTLLVAPVVIPRKDGTLALAAIAFVSPPSVPALPPGTVINVDFTQTLADGTTVTGTSTLVQVDHRRARATTTATLNGETRTATTEAELLREEGNEAELRSRTVDDNGHVAETLVRQVHDGDKVDMEATIRTEDGEYEVTMTRTPVDENTLKFDITFKDSDVKQTTTINLDSGSHHHHHHAEQ |
| BBHp2 | MTKTLAVAFSFAVFDENGKPRVFTTVFLLSAEDLDVTGEVKQKVKSTTTNSDGTKTTTESETVQKGEKELKVKTTSEGGDAKVEAESTFTPVEITEDEAKFKGKTVTSDGRVAESEVVQKRDGDKIFTKTTIKEDGKEYEIEAEVTYEKGGKIVVKGTVPNLGNTKFEAEIEIEGSHHHHHHAEQ |
| BBHp3 | MAPPLVVLAPVAYLDKDNKPRVIVVGFLDPSVAVKEDEKIHMKVKSTTVYDDGTTFKAEGRGVVVKPGHVEGEVTAESPVGTIEARFEVEWEVEEGGTAKGEAVVHYPDSEPIVIKQETTYENGTSTTKSTFDDGHGTQTLTGTMTIIDKKNSVATVTFDSGHPGTTTSEITLEGSHHHHHHAEQ |
| BBHp4 | MNLLTLIFLFAYFDANGNPVVFPLAVTIDASDFDIKKEVFTEGESTVTTADGTVTTVKTKTKQEGKEVTKAKGVATGGSGTVTAETTVTPIKVDEDVAEFTAVTKNSDGTVINTTVTQKRDGDKIHVTAKYEIPGKTYTMEGEVTIHPGGVIEATFKVPDLGNAVGKATLKILGSHHHHHHAEQ |
| BBHp5 | MKNFVIVVPLLYKDDDGNWRVAVLAMYVERRGKELPEKATLEGKAVQESEKVKKIEIKWVTTLEDSKNARTEAEFTVDGKKIRATAEVRLVSSDGDRSVTEAVATGENGEKSRSRMETTEKGDEITAKGTIEFEDGKMEVEVKAKVDEDGKAKVEAEIKGLVPTKIEAEITYVGSHHHHHHAEQ |
| BBHp6 | MTPLRVLPVIVSFIDEDGNLVWLGLAFYAPEVPQAPAPGSRARIEVKTYQPKYGVIESTATATYVDQRTARITFETRVGDKVYTGEATITVTSVEGGTVEAETEGTIDGGPPVRVTATTTGEGSKQTAEVKLHEPGREIEVEFELTPVDGTTYRIEGYIKNLGSKVEVTVTLERGSHHHHHHAEQ |
| BBHp7 | MNYGLYPLLLFPIGPDGRPWFIALPFAVEGSNNETVPGAQYELTTQQTLPDGQVVTGQATVTILSETTMELKGTATVDGKPYAFTAKFEILSRDGNEFEIHSTAEGSGGWRSEIKIKQTYKEGSVELEAVLEDDAGIHHIKATVTYNSDGTFNVEVVIDGDQKITISQTWTQLGSHHHHHHAEQ |
| BBHp8 | MKYPAMVITAAVLRGPEGKPVVITLALVFSDSGLDLKPGDRFRTKSVTESDTMPTVELEAEGEIVGPGEYESTARAFTPDGEGVARTRAKVVELEGDFAVVESETENSNGYKLKITIKQKQDGDTVFSEGVITGDLPEVKIKLKAKQLSPTQVSVELEIEGPSKVKLKTETTFVGSHHHHHHAEQ |
| BBHp9 | MAPPPVLLFVIPLADEDGRIRLVGLPVPLTGGAPPLPPGTRLRLETKTEIPGYGTYTLKSEAVYPDATTAEIESTLIVDGEVKHGHVTFTGTPTGNGQVTGTFTTSFPENTTQTFSTTVTSSNGTDSVTATVTTPDATYTFKGTITLDPDGKFLAEFTVTDKKTQTSKIEAELLGSHHHHHHAEQ |
| $BBH1^{apo}$ | MHHHHHHGSEKVPPEWQLEIDVVSGEKGLKLRINATLRYRREPQVVEADVELYDGDKVVRLRVRTKVEIKKEGNKAFVEAEAEDLDGRGLRLKIKLEIKKEGNTYEFEGEVYSYKLNEKHEVKGTAVVVDDETITGEAEVEGPFNLKFTFTLSTVAEQ |
| $BBH2^{apo}$ | MHHHHHHGSKPGTRFEAEIKIKVEGEEDDVIEGKAEGEFLGPDEIKAEAKFKDSKTDEEIKVKAEARIVEERDGKTVVLVKAKSEGKNPLELEARTEVTKEPGVSRFRTELEVGGGKKVLRGEGTVREENGERLKLEFTIYGDKKVKIEADIRIPAEQ |
| $BBH3^{apo}$ | MHHHHHHGSREGLKLRIEMRITLEDGREYNIRIEAEVEIRDGNITKVESEFYSEETGKRYKSEGKFERLPGPPGTVRLRGELVYDSDGPRRFLLEGEFREEDGVLLGEAEIHDLNTGAVYRARIEAEELEDGRLLVRAEVRGPVNFRIESIITELAEQ |
| $BBH4^{apo}$ | MHHHHHHGSDAGKVYKLKVEAEIEDEKPRKIKMEATLTVVSPDHLELEGTADNGVDGEKIKVRGKARLLGRDGDEIEVTAEAEAFGNGKAVARLKAKAVKKGDEAKVEAEAVLETTGKKLKIKAEVKVLPGKGIEAEAEVTPGFKLKMKVEVIEEAEQ |
| $BBH5^{apo}$ | MHHHHHHGSEEGHRLEAKMKIYDEKTGKKAETLWAEFEKLSPDRLRGRAVVVFEDDPKPIVIEVEARLLERRDGRAVVEVRVEVEGDPELTITLRAEITPEDGVLRVRATAYSEKTGEEIKIEAEAERVGDGKVRVRIDLKDERKTKAEALVELKAEQ |

| | |
|---|---|
| $BBH6^{apo}$ | MHHHHHHGSGNGVKVKWKVKATDKETGEVWELEGEALVEKKGNVVKLDGEVKV<br>PGTDEILHFKVESELLSEENGVKKLHTKLVSYPPKEIEVEVDTTFTEKEGKTEVKGKI<br>VNKETGEENEVTGEITYDGKGNYKAKLEISGALNAEIDLEIKVEAEQ |
| $BBL1^{apo}$ | MEGEIKLKQTIKYDDPNNKEYTINATWHYDKDGVITLPSATVTKDGNETRKVQARL<br>TPTKKEGNTRTYDLELLYLDKSPLRATGTIELTVTGNQITAKRTLYFPDTNTVYEFED<br>KYEFPGNNTAKITGKSLNNPYIEYTATFEYPGSGHHHHHHAEQ |
| $BBL2^{apo}$ | MMGDEFESKEVITYHEPLNKTIYAESKGVLKEGGVLEIEGEAKIEGDDKVIKFKAVQ<br>TPVGEENGELRYEVETVIEGPEEVRMREEWVFTRRGDRLDIRGTLHVEETGEVHELE<br>GEMVITPEGPSEAVIRVRGPLDLTVRREFILPGSGHHHHHHAEQ |
| $BBL4^{apo}$ | MKTTLKGTVTVTDVATGEEVATFKVEATYYSDGTLKYKLTATYPDGSGTYTVTGTI<br>KYEYAGGNKWKGTGEQKYDDPEKVTLKIESEAEYEGDRVTIRARAEAEGGGVVYE<br>VDAEQLVDDGKRLEWEAEYRGPAELRARAVLEREGSGHHHHHHAEQ |
| $BBL6^{apo}$ | MGTKFKAKAVLETKDEKKTVIEAELEGEVKEGGKVVVRGKAKVKGEKEEVEFEQVI<br>TPVGEGDGKFRWEVETVVKYPKEIRATHVVTGEVDGDKVTFEVEVHLHETGETYHG<br>RGEVVVTEDGLEKAVVHYEKPLDATLTITYEKKGSGHHHHHHAEQ |
| $BBL8^{apo}$ | MPGKPVASEIEYKDLTTGEKPIVVKVKYTYEGNGKIKGKASYVDPKTKKTHTIDIEET<br>QEWTDGKKATVTVKGYDKDRNEEWEFKGEWEKVDENRVEFTGEFKISGEEKPYKF<br>EGEQVWKDEKTAEARWKVTTGPKIEIHAKYKVEGSGHHHHHHAEQ |
| $BBL9^{apo}$ | MEVRSETHVEVYSLPDNELVYEGTFEITYHPGGRATGSGEFTDAKTGERFGLEFEIEV<br>TSRAGNTVEETATYHYSGDDPRTVKVEATLVFEDGVIHATATVHDTDYPEPIHAEGT<br>LTPLEGNTWHYEVRYLSPVPMIQRMEGKLLGSGHHHHHHAEQ |
| $BBL10^{apo}$ | MDARLRFEAKIVSKDDGNTVVSLSGEATWEGGRRLTLTFTGVNEKTKTPISGRAVVE<br>FPAPENGVTRIVVTAEVTDGSPYRYTAEYEQTEEDGKWYTKGVITLEGSSVKPEEVT<br>AEATWDGGKLTIKSTSTGASNQEIEQTYTFLGSGHHHHHHAEQ |
| $BBHp1^{apo}$ | MHHHHHHGSGTVINVDFTQTLADGTTVTGTSTLVQVDHRRARATTTATLNGETRTA<br>TTEAELLREEGNEAELRSRTVDDNGHVAETLVRQVHDGDKVDMEATIRTEDGEYEV<br>TMTRTPVDENTLKFDITFKDSDVKQTTTINLDSAEQ |
| $BBHp3^{apo}$ | MHHHHHHGSDEKIHMKVKSTTVYDDGTTFKAEGRGVVVKPGHVEGEVTAESPVGT<br>IEARFEVEWEVEEGGTAKGEAVVHYPDSEPIVIKQETTYENGTSTTKSTFDDGHGTQT<br>LTGTMTIIDKKNSVATVTFDSGHPGTTTSEITLEAEQ |
| $BBHp4^{apo}$ | MHHHHHHGSEVFTEGESTVTTADGTVTTVKTKTKQEGKEVTKAKGVATGGSGTVT<br>AETTVTPIKVDEDVAEFTAVTKNSDGTVINTTVTQKRDGDKIHVTAKYEIPGKTYTM<br>EGEVTIHPGGVIEATFKVPDLGNAVGKATLKILAEQ |
| $BBHp5^{apo}$ | MHHHHHHGSEKATLEGKAVQESEKVKKIEIKWVTTLEDSKNARTEAEFTVDGKKIR<br>ATAEVRLVSSDGDRSVTEAVATGENGEKSRSRMETTEKGDEITAKGTIEFEDGKMEV<br>EVKAKVDEDGKAKVEAEIKGLVPTKIEAEITYVAEQ |
| $BBHp6^{apo}$ | MHHHHHHGSPAPGSRARIEVKTYQPKYGVIESTATATYVDQRTARITFETRVGDKVY<br>TGEATITVTSVEGGTVEAETEGTIDGGPPVRVTATTTGEGSKQTAEVKLHEPGREIEV<br>EFELTPVDGTTYRIEGYIKNLGSKVEVTVTLERAEQ |
| $BBHp7^{apo}$ | MHHHHHHGSETVPGAQYELTTQQTLPDGQVVTGQATVTILSETTMELKGTATVDGK<br>PYAFTAKFEILSRDGNEFEIHSTAEGSGGWRSEIKIKQTYKEGSVELEAVLEDDAGIHH<br>IKATVTYNSDGTFNVEVVIDGDQKITISQTWTQLAEQ |
| sumoH1 | MHHHHHHGSMSDSEVNQEAKPEVKPEVKPETHINLKVSDGSSEIFFKIKKTTPLRRL<br>MEAFAKRQGKEMDSLRFLYDGIRIQADQTPEDLDMEDNDIIEAHREQIGGGTPTPEEI<br>AFFVVGVLSAVLAAILSEQAEQ |
| sumoH2 | MHHHHHHGSMSDSEVNQEAKPEVKPEVKPETHINLKVSDGSSEIFFKIKKTTPLRRL<br>MEAFAKRQGKEMDSLRFLYDGIRIQADQTPEDLDMEDNDIIEAHREQIGGGTKENVE<br>IAASAMAILLGSLLPVRPDVAEQ |
| sumoH3 | MHHHHHHGSMSDSEVNQEAKPEVKPEVKPETHINLKVSDGSSEIFFKIKKTTPLRRL<br>MEAFAKRQGKEMDSLRFLYDGIRIQADQTPEDLDMEDNDIIEAHREQIGGGTLSVAD<br>LAAFGFMLALAAYVARQRESAEQ |
| sumoH6 | MHHHHHHGSMSDSEVNQEAKPEVKPEVKPETHINLKVSDGSSEIFFKIKKTTPLRRL<br>MEAFAKRQGKEMDSLRFLYDGIRIQADQTPEDLDMEDNDIIEAHREQIGGGTMSKEE<br>KLATILAAISSVIASQEDLNAEQ |
| sumoH6ub | MHHHHHHMSDSEVNQEAKPEVKPEVKPETHINLKVSDGSSEIFFKIKKTTPLRRLME<br>AFAKRQGKEMDSLRFLYDGIRIQADQTPEDLDMEDNDIIEAHREQIGGSGGSMSKEE<br>KLATILAAISSVIASQEDLNGGSGGMQIFVKTLTGKTITLEVEPSDTIENVKAKIQDKE<br>GIPPDQQRLIFAGKQLEDGRTLSDYNIQKESTLHLVLRLRGGAEQ |

| | |
| --- | --- |
| sumoL4 | MHHHHHHGSMSDSEVNQEAKPEVKPEVKPETHINLKVSDGSSEIFFKIKKTTPLRRLMEAFAKRQGKEMDSLRFLYDGIRIQADQTPEDLDMEDNDIIEAHREQIGGGTTLLPFPFIFPPLPEAEQ |
| sumoL6 | MHHHHHHGSMSDSEVNQEAKPEVKPEVKPETHINLKVSDGSSEIFFKIKKTTPLRRLMEAFAKRQGKEMDSLRFLYDGIRIQADQTPEDLDMEDNDIIEAHREQIGGGTMEKLFALLLFPVLPAEQ |
| sumoL8 | MHHHHHHGSMSDSEVNQEAKPEVKPEVKPETHINLKVSDGSSEIFFKIKKTTPLRRLMEAFAKRQGKEMDSLRFLYDGIRIQADQTPEDLDMEDNDIIEAHREQIGGGTKYKFPLYPGFYFPEAEQ |
| sumoL9 | MHHHHHHGSMSDSEVNQEAKPEVKPEVKPETHINLKVSDGSSEIFFKIKKTTPLRRLMEAFAKRQGKEMDSLRFLYDGIRIQADQTPEDLDMEDNDIIEAHREQIGGGTPLPVILVFGEHLLLAEQ |
| sumoHp6 | MHHHHHHGSMSDSEVNQEAKPEVKPEVKPETHINLKVSDGSSEIFFKIKKTTPLRRLMEAFAKRQGKEMDSLRFLYDGIRIQADQTPEDLDMEDNDIIEAHREQIGGTPLRVLPVIVSFIDEDGNLVWLGLAFYAPEVPQAAEQ |
| sumoHp7 | MHHHHHHGSMSDSEVNQEAKPEVKPEVKPETHINLKVSDGSSEIFFKIKKTTPLRRLMEAFAKRQGKEMDSLRFLYDGIRIQADQTPEDLDMEDNDIIEAHREQIGGMNYGLYPLLLFPIGPDGRPWFIALPFAVEGSNNAEQ |
| $\Delta BBH6^{apo}$ | MHHHHHHGSGNGVKVKWKVKATDKETGEVWELEGEALVEKKGNVVKLDGEVKVPGTDEILHFKVESELLSEENGVKKLHTKLVSYPPKEIEVEVDTTFTEKEGKTEVKGKIVNKETGEENEVTGEITYDGKGNYKAKLEISGAAEQ |

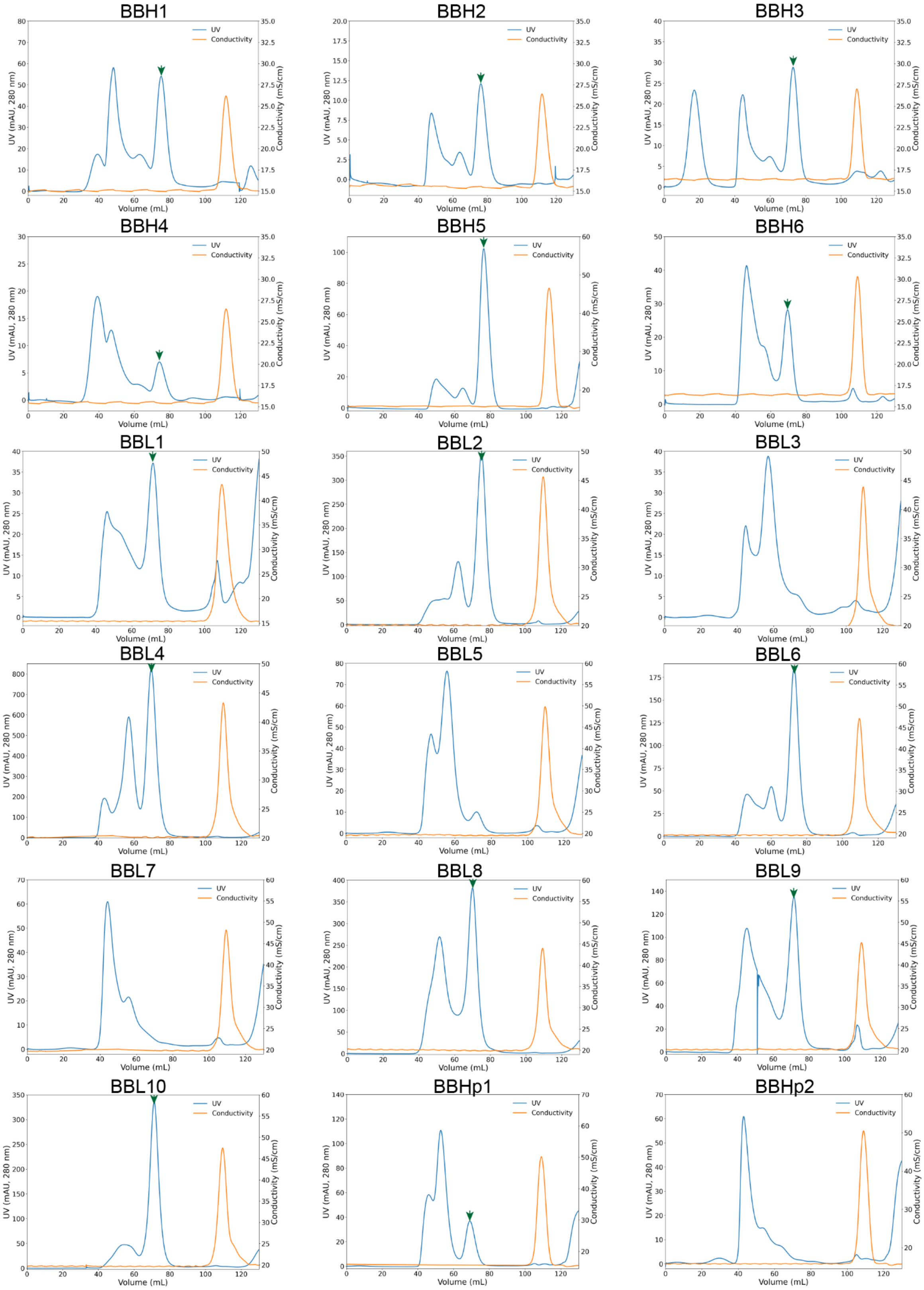

BBH1
BBH2
BBH3
BBH4
BBH5
BBH6
BBL1
BBL2
BBL3
BBL4
BBL5
BBL6
BBL7
BBL8
BBL9
BBL10
BBHp1
BBHp2
UV (mAU, 280 nm)
Conductivity (mS/cm)
Volume (mL)
UV
Conductivity

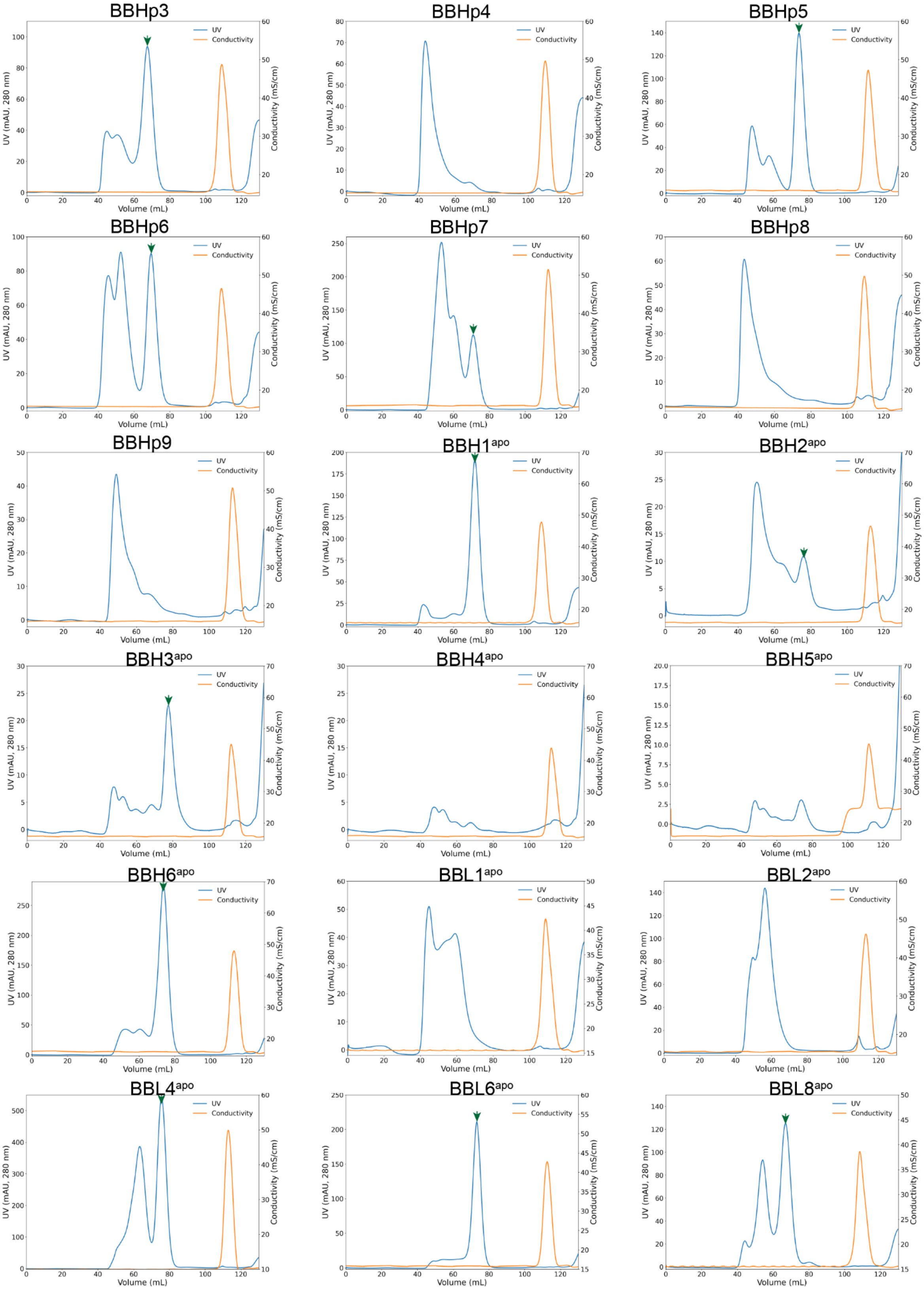

BBHp3
BBHp4
BBHp5
BBHp6
BBHp7
BBHp8
BBHp9
BBH1$^{apo}$
BBH2$^{apo}$
BBH3$^{apo}$
BBH4$^{apo}$
BBH5$^{apo}$
BBH6$^{apo}$
BBL1$^{apo}$
BBL2$^{apo}$
BBL4$^{apo}$
BBL6$^{apo}$
BBL8$^{apo}$
UV (mAU, 280 nm)
Conductivity (mS/cm)
Volume (mL)
UV
Conductivity

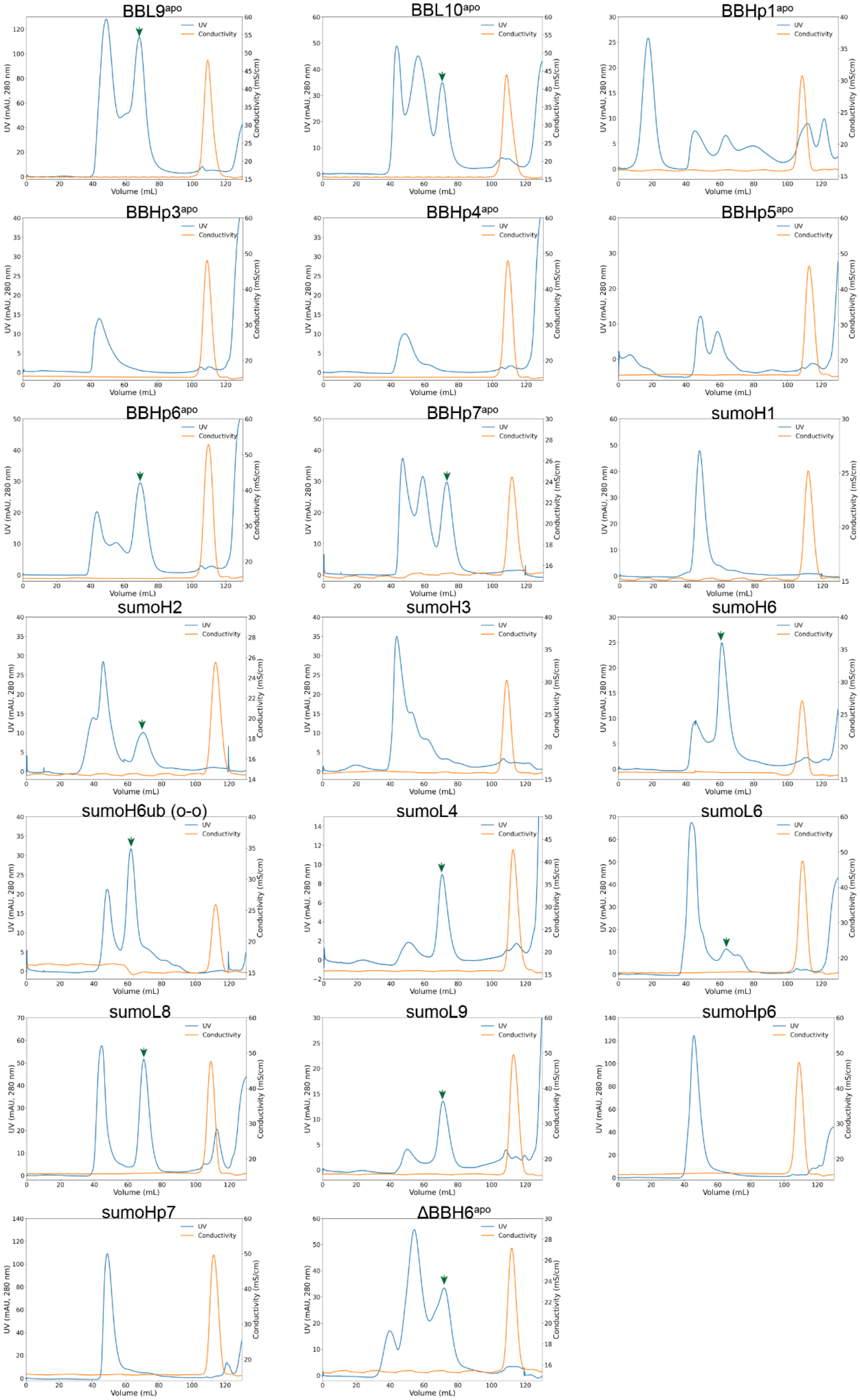

BBL9$^{apo}$
UV
Conductivity
UV (mAU, 280 nm)
0 20 40 60 80 100 120
Conductivity (mS/cm)
15 20 25 30 35 40 45 50 55 60
Volume (mL)
0 20 40 60 80 100 120
BBL10$^{apo}$
UV
Conductivity
UV (mAU, 280 nm)
0 10 20 30 40 50 60
Conductivity (mS/cm)
15 20 25 30 35 40 45 50 55 60
Volume (mL)
0 20 40 60 80 100 120
BBHp1$^{apo}$
UV
Conductivity
UV (mAU, 280 nm)
0 5 10 15 20 25 30
Conductivity (mS/cm)
15 20 25 30 35 40
Volume (mL)
0 20 40 60 80 100 120
BBHp3$^{apo}$
UV
Conductivity
UV (mAU, 280 nm)
0 5 10 15 20 25 30 35 40
Conductivity (mS/cm)
20 30 40 50 60
Volume (mL)
0 20 40 60 80 100 120
BBHp4$^{apo}$
UV
Conductivity
UV (mAU, 280 nm)
0 5 10 15 20 25 30 35 40
Conductivity (mS/cm)
20 30 40 50 60
Volume (mL)
0 20 40 60 80 100 120
BBHp5$^{apo}$
UV
Conductivity
UV (mAU, 280 nm)
0 10 20 30 40
Conductivity (mS/cm)
20 30 40 50 60
Volume (mL)
0 20 40 60 80 100 120
BBHp6$^{apo}$
UV
Conductivity
UV (mAU, 280 nm)
0 10 20 30 40 50
Conductivity (mS/cm)
20 30 40 50 60
Volume (mL)
0 20 40 60 80 100 120
BBHp7$^{apo}$
UV
Conductivity
UV (mAU, 280 nm)
0 10 20 30 40 50
Conductivity (mS/cm)
16 18 20 22 24 26 28 30
Volume (mL)
0 20 40 60 80 100 120
sumoH1
UV
Conductivity
UV (mAU, 280 nm)
0 10 20 30 40 50 60
Conductivity (mS/cm)
15 20 25 30
Volume (mL)
0 20 40 60 80 100 120
sumoH2
UV
Conductivity
UV (mAU, 280 nm)
0 5 10 15 20 25 30 35 40
Conductivity (mS/cm)
14 16 18 20 22 24 26 28 30
Volume (mL)
0 20 40 60 80 100 120
sumoH3
UV
Conductivity
UV (mAU, 280 nm)
0 5 10 15 20 25 30 35 40
Conductivity (mS/cm)
15 20 25 30 35 40
Volume (mL)
0 20 40 60 80 100 120
sumoH6
UV
Conductivity
UV (mAU, 280 nm)
0 5 10 15 20 25 30
Conductivity (mS/cm)
15 20 25 30 35 40
Volume (mL)
0 20 40 60 80 100 120
sumoH6ub (o-o)
UV
Conductivity
UV (mAU, 280 nm)
0 5 10 15 20 25 30 35 40
Conductivity (mS/cm)
15 20 25 30 35 40
Volume (mL)
0 20 40 60 80 100 120
sumoL4
UV
Conductivity
UV (mAU, 280 nm)
−2 0 2 4 6 8 10 12 14
Conductivity (mS/cm)
15 20 25 30 35 40 45 50
Volume (mL)
0 20 40 60 80 100 120
sumoL6
UV
Conductivity
UV (mAU, 280 nm)
0 10 20 30 40 50 60 70
Conductivity (mS/cm)
20 30 40 50 60
Volume (mL)
0 20 40 60 80 100 120
sumoL8
UV
Conductivity
UV (mAU, 280 nm)
0 10 20 30 40 50 60 70
Conductivity (mS/cm)
20 30 40 50 60
Volume (mL)
0 20 40 60 80 100 120
sumoL9
UV
Conductivity
UV (mAU, 280 nm)
0 5 10 15 20 25 30
Conductivity (mS/cm)
20 30 40 50 60
Volume (mL)
0 20 40 60 80 100 120
sumoHp6
UV
Conductivity
UV (mAU, 280 nm)
0 20 40 60 80 100 120 140
Conductivity (mS/cm)
20 30 40 50 60
Volume (mL)
0 20 40 60 80 100 120
sumoHp7
UV
Conductivity
UV (mAU, 280 nm)
0 20 40 60 80 100 120 140
Conductivity (mS/cm)
20 30 40 50 60
Volume (mL)
0 20 40 60 80 100 120
ΔBBH6$^{apo}$
UV
Conductivity
UV (mAU, 280 nm)
0 10 20 30 40 50 60
Conductivity (mS/cm)
16 18 20 22 24 26 28 30
Volume (mL)
0 20 40 60 80 100 120

**Supplementary Figure 2 | Preparative size-exclusion chromatography of expressed proteins.**

*UV absorbance at 280 nm is shown in blue and conductivity in orange. Green arrowheads indicate the peaks collected and pooled for subsequent experiments.*

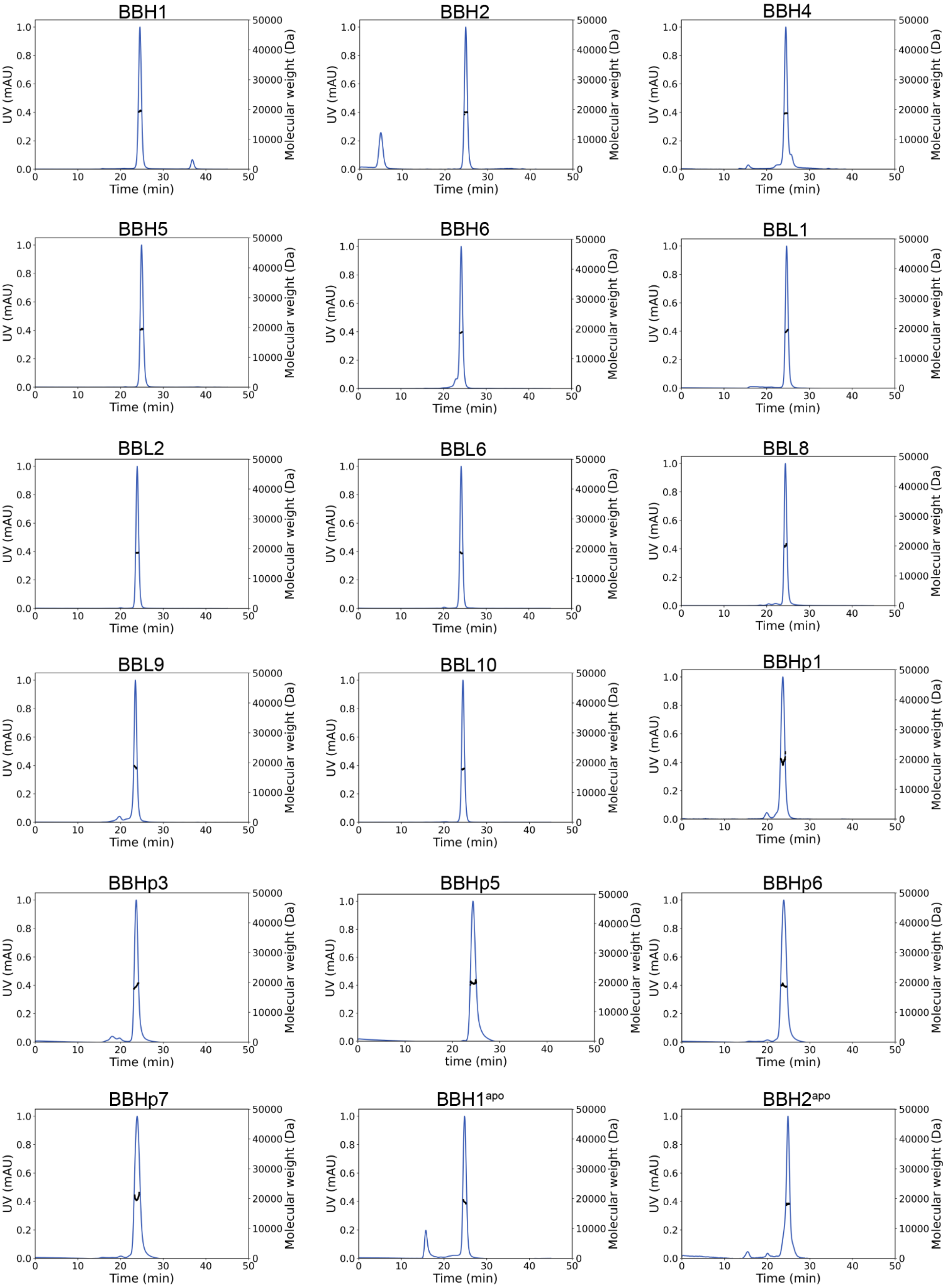

BBH1
BBH2
BBH4
BBH5
BBH6
BBL1
BBL2
BBL6
BBL8
BBL9
BBL10
BBHp1
BBHp3
BBHp5
BBHp6
BBHp7
$BBH1^{apo}$
$BBH2^{apo}$
UV (mAU)
0.0 0.2 0.4 0.6 0.8 1.0
Molecular weight (Da)
0 10000 20000 30000 40000 50000
Time (min)
time (min)
0 10 20 30 40 50

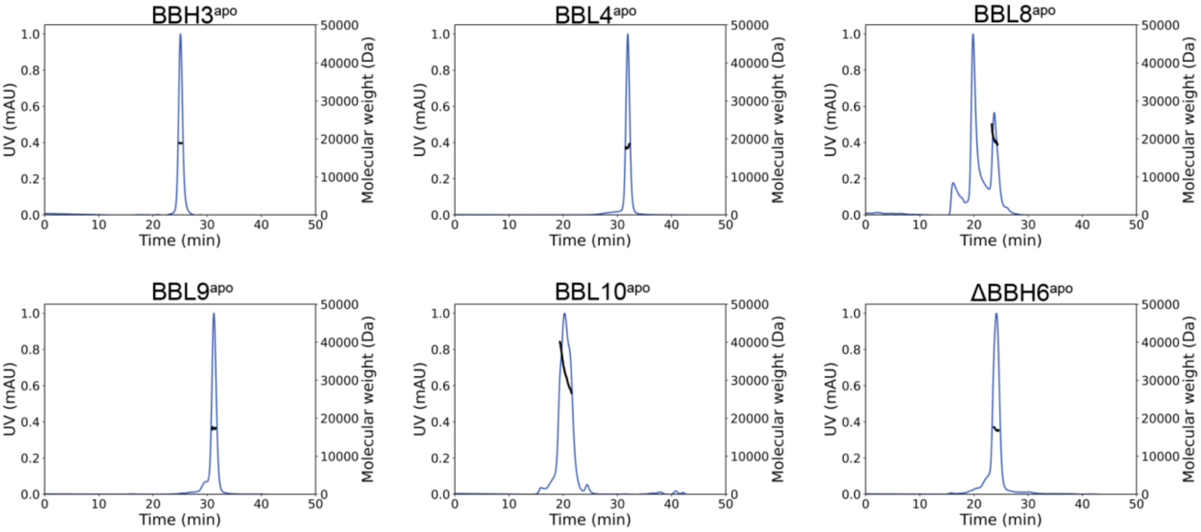


**Supplementary Figure 3 | SEC–MALS analysis of designed β-barrel proteins.**

*UV absorbance at 280 nm (blue, left axis) and measured molar mass (black, right axis) are shown for the apo and genetically fused holo constructs. Proteins were analysed on a Superdex 75 Increase 10/300 GL column, except for $BBL4^{apo}$ and $BBL9^{apo}$, which were analysed on a Superdex 200 Increase 10/300 GL column.*

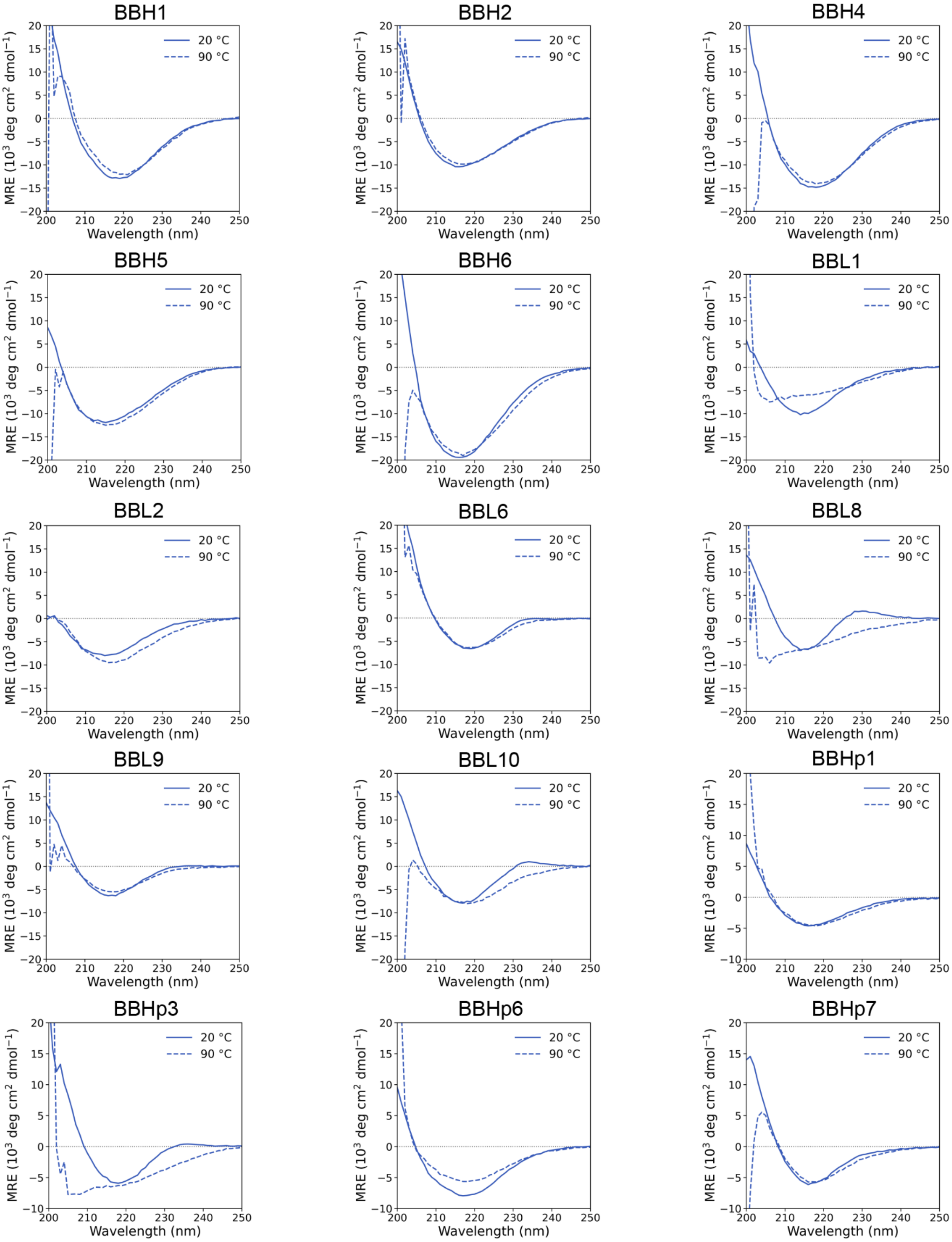

BBH1
BBH2
BBH4
BBH5
BBH6
BBL1
BBL2
BBL6
BBL8
BBL9
BBL10
BBHp1
BBHp3
BBHp6
BBHp7
MRE ($10^3$ deg $cm^2$ $dmol^{-1}$)
Wavelength (nm)
20 °C
90 °C
20 15 10 5 0 −5 −10 −15 −20
200 210 220 230 240 250

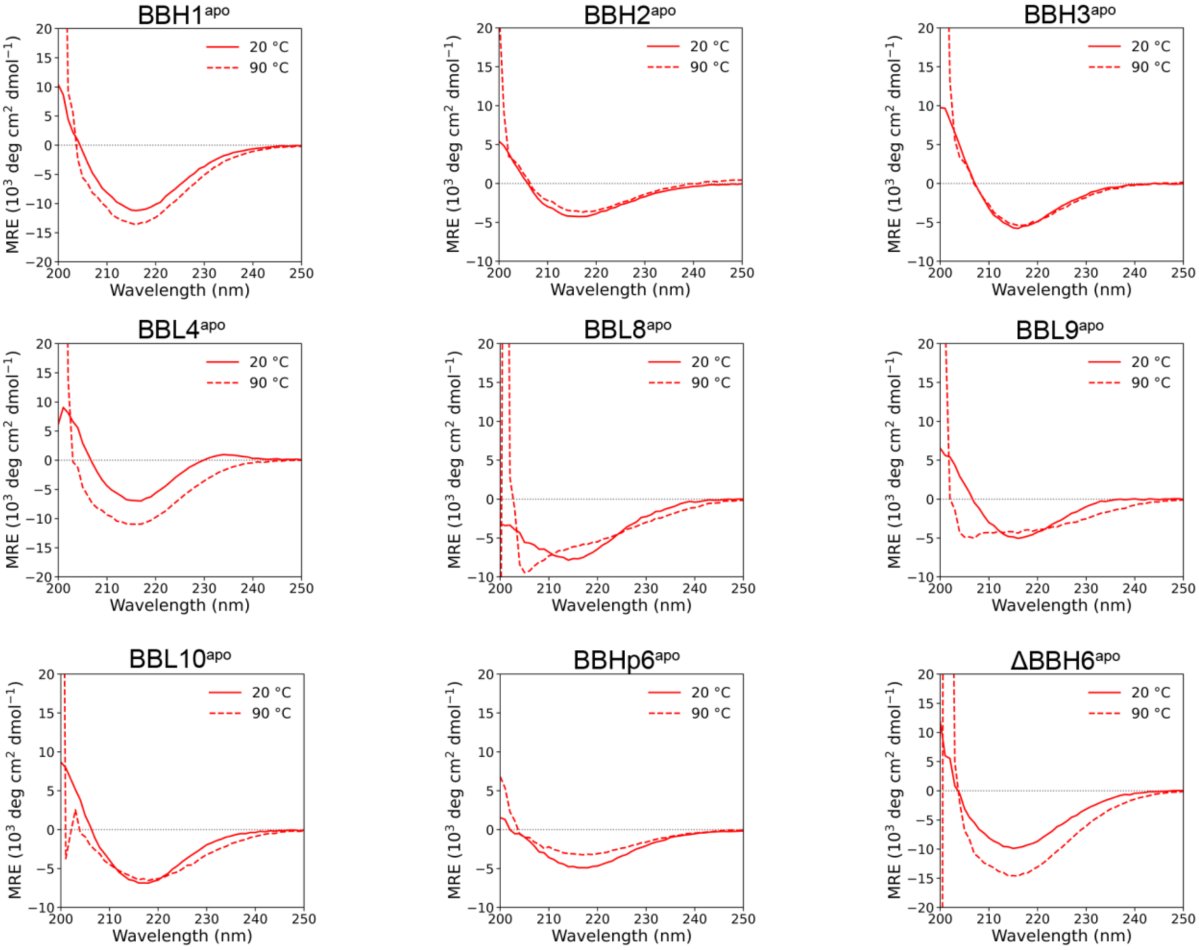


BBH1apo
MRE (10³ deg cm² dmol⁻¹)
20 15 10 5 0 −5 −10 −15 −20
20 °C
90 °C
200 210 220 230 240 250
Wavelength (nm)
BBH2apo
MRE ($10^3$ deg $cm^2$ $dmol^{-1}$)
20 15 10 5 0 −5 −10
20 °C
90 °C
200 210 220 230 240 250
Wavelength (nm)

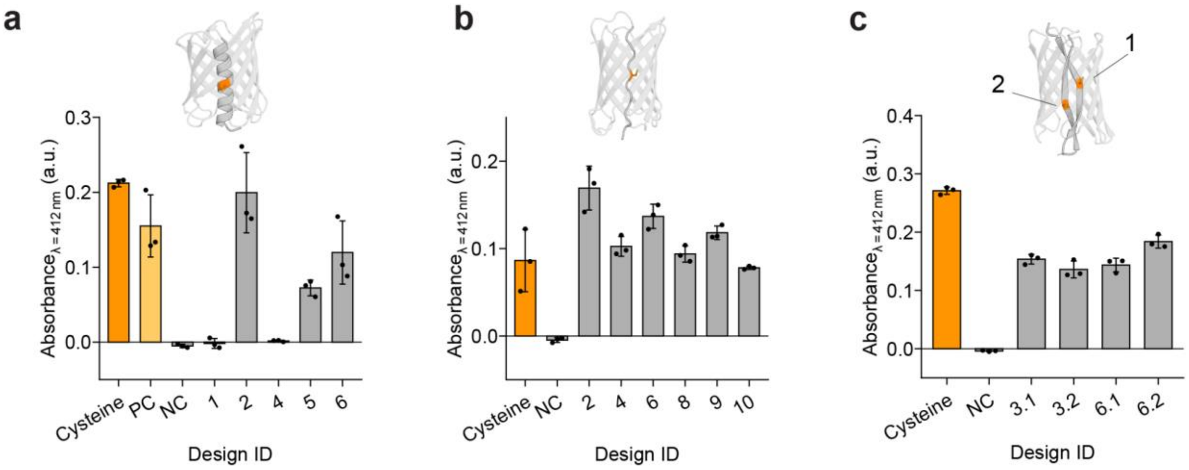


**Supplementary Figure 5. Thiol accessibility following protein denaturation.**

***a–c,*** *Thiol accessibility of chemically denatured BBH (a), BBL (b) and BBHp (c) designs containing cysteines at the indicated positions within the internal peptide elements, measured using Ellman’s reagent (DTNB). PC denotes a positive-control protein containing a solvent-exposed cysteine, and NC denotes a negative-control protein lacking cysteines.*

**Supplementary Table 2 | Crystallographic data collection and refinement statistics for BBH3 and BBHp7 structures.**

| Parameter | BBH3 (pdb 32TF) | BBHp7 (pdb 32TG) |
| --- | --- | --- |
| Beamline | MASSIF-1 | MASSIF-3 |
| Wavelength (Å) | 0.96546 | 0.96770 |
| Space group | P 2 21 21 | P 1 21 1 |
| Cell constants<br>a, b, c, α, β, γ | 35.04Å 59.87Å 69.16Å<br>90.00° 90.00° 90.00° | 42.92Å 112.00Å 43.40Å<br>90.00° 117.05° 90.00° |
| Resolution (Å) | 31.26 – 2.50 | 38.23 – 2.01 |
| % Data completeness<br>(in resolution range) | 94 | 93.1 |
| Rmerge | 0.14 | 0.11 |
| $< I / \sigma(I) >$ | 2.3 (at 2.51Å) | 1.26 (at 2.01Å) |
| Refinement program | PHENIX 2.0_5885 | PHENIX 2.0_5885 |
| R, Rfree | 0.245, 0.268 | 0.208, 0.257 |
| Rfree test set | 258 reflections (4.77%) | 1042 reflections (4.3%) |
| Wilson B-factor ($Å^2$) | 35.8 | 34.0 |
| Anisotropy | 0.995 | 0.543 |
| Bulk solvent ksol(e/Å3), Bsol(Å2) | 0.38, 36.8 | 0.41, 42.5 |
| L-test for twinning | $< \lvert L \rvert > = 0.48$, $< L^2 > = 0.33$ | $< \lvert L \rvert > = 0.49$, $< L^2 > = 0.32$ |
| Estimated twinning fraction | No twinning to report | 0.056 for l,-k,h |
| Fo,Fc correlation | 0.91 | 0.95 |
| Total number of atoms | 2765 | 5368 |
| Average B, all atoms (Å2) | 44.0 | 49.0 |

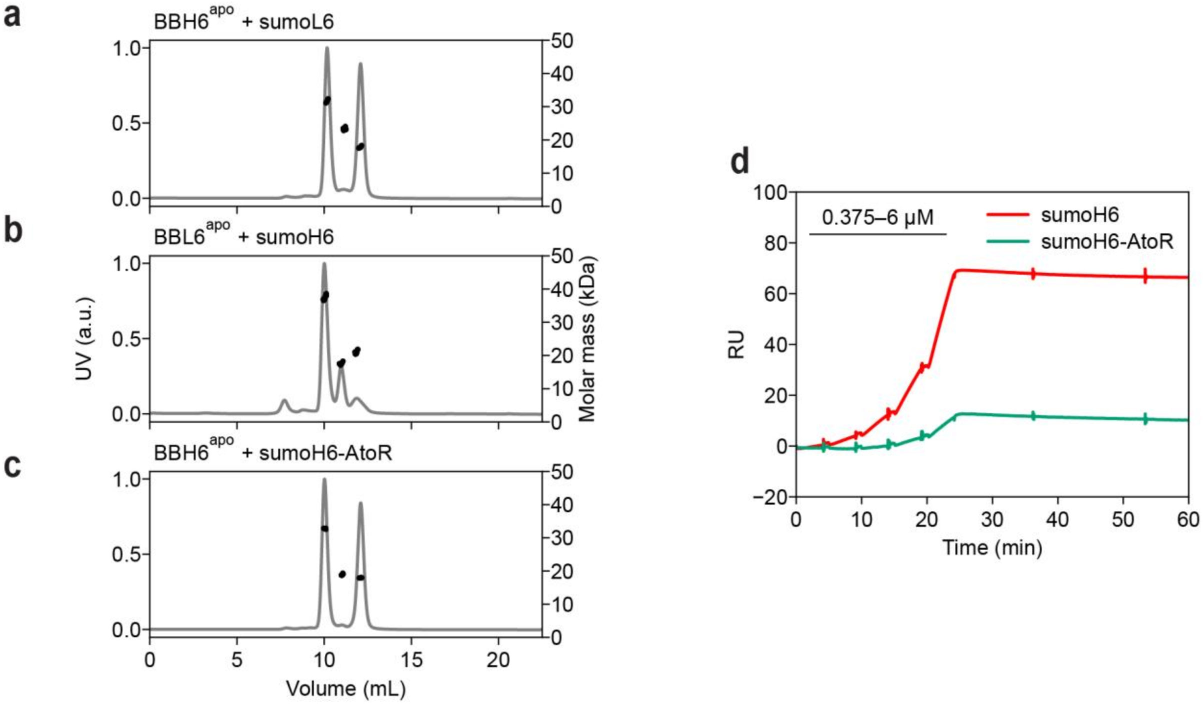


**Supplementary Figure 6 | Specificity of barrel–peptide recognition.**

***a,b,*** *SEC–MALS profiles of non-cognate barrel–peptide pairs:* $BBH6^{apo}$ *incubated with sumoL6 (a) and* $BBL6^{apo}$ *incubated with sumoH6 (b).*

***c,*** *SEC–MALS profile of* $BBH6^{apo}$ *incubated with sumoH6-AtoR, containing an alanine-to-arginine substitution within the H6 peptide.*

***d,*** *SPR sensorgrams of* $BBH6^{apo}$ *binding to immobilized sumoH6 (red) and sumoH6-AtoR (green) over an analyte concentration range of 0.375–6 µM. The arginine substitution markedly reduces the binding response relative to the unmodified peptide.*

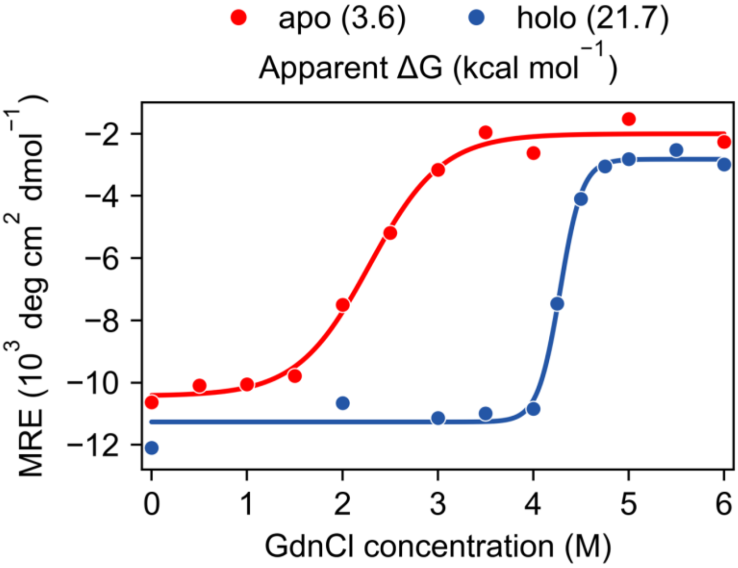


**Supplementary Figure 7 | Chemical denaturation of apo and holo BBH6 constructs.**

*Guanidine hydrochloride (GdnCl)-induced unfolding of $BBH6^{apo}$ (red) and genetically fused $BBH6^{holo}$ (blue), monitored by mean residue ellipticity (MRE) at 215 nm. Solid lines represent fits to a two-state unfolding model. The fitted apparent unfolding free energies are indicated in the legend. The holo construct exhibits a higher denaturation midpoint and a steeper unfolding transition than the apo construct.*

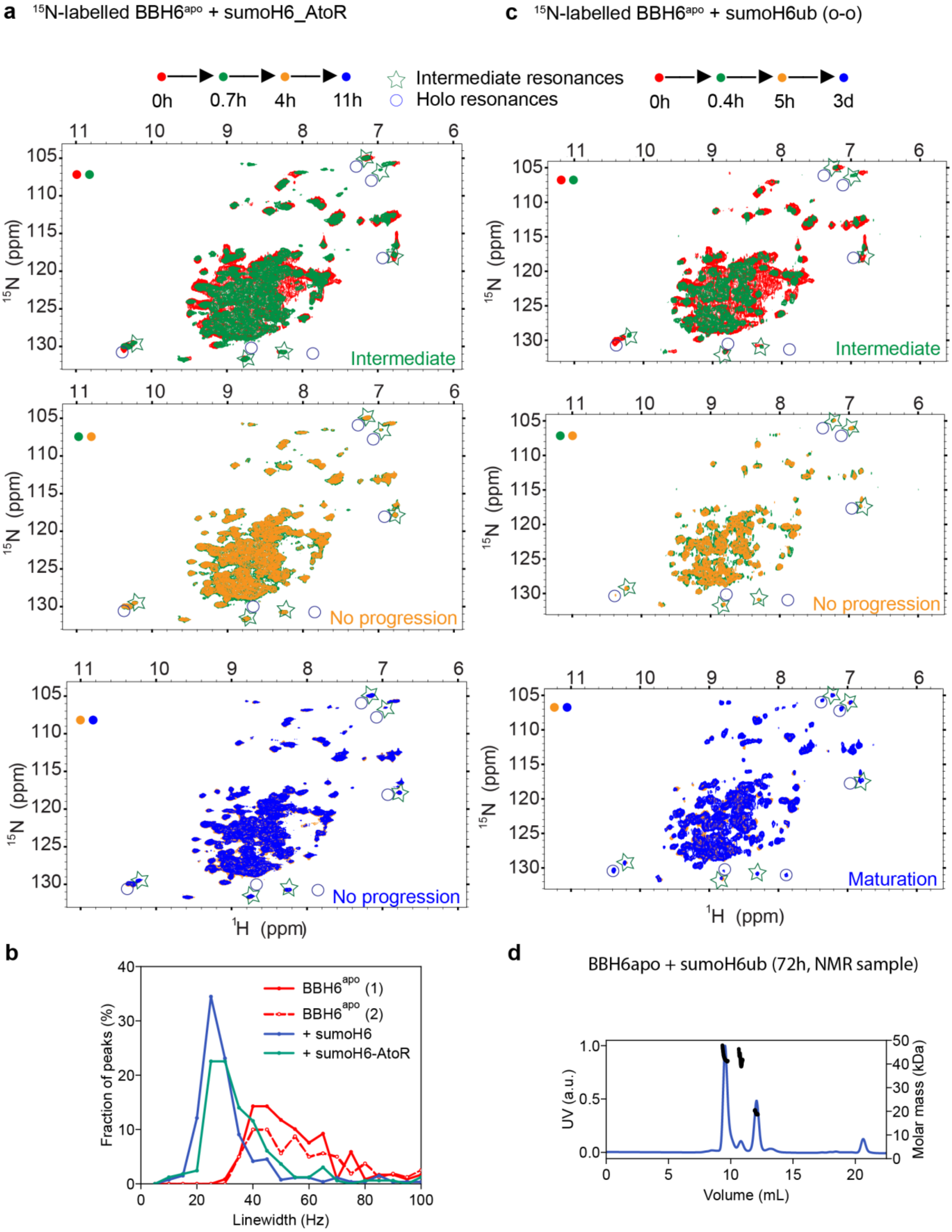


***Supplementary Figure 8 | Effects of peptide mutation and steric restriction on conformational maturation of BBH6$^{apo}$.***

***a,*** *Time-series $^{1}$H–$^{15}$N HSQC spectra of $^{15}$N-labelled BBH6$^{apo}$ following addition of unlabelled sumoH6-AtoR. Initial peak sharpening is observed, with no detectable subsequent conformational maturation over 11 h.*

***b,*** *Distributions of $^1H$ resonance linewidths for $BBH6^{apo}$ from two independent samples and following addition of sumoH6 or sumoH6-AtoR.*

***c,*** *Time-series $^1H$–$^{15}N$ HSQC spectra of $^{15}N$-labelled $BBH6^{apo}$ following addition of unlabelled sumoH6ub. Steric restriction of both peptide termini delays conformational maturation, with spectral changes observed over three days. In a and c, green stars and blue circles indicate selected intermediate-associated and holo-associated resonance positions, respectively.*

***d,*** *SEC–MALS profile of the $BBH6^{apo}$ –sumoH6ub mixture following 72 h of incubation during the NMR experiment, showing incomplete complex formation.*

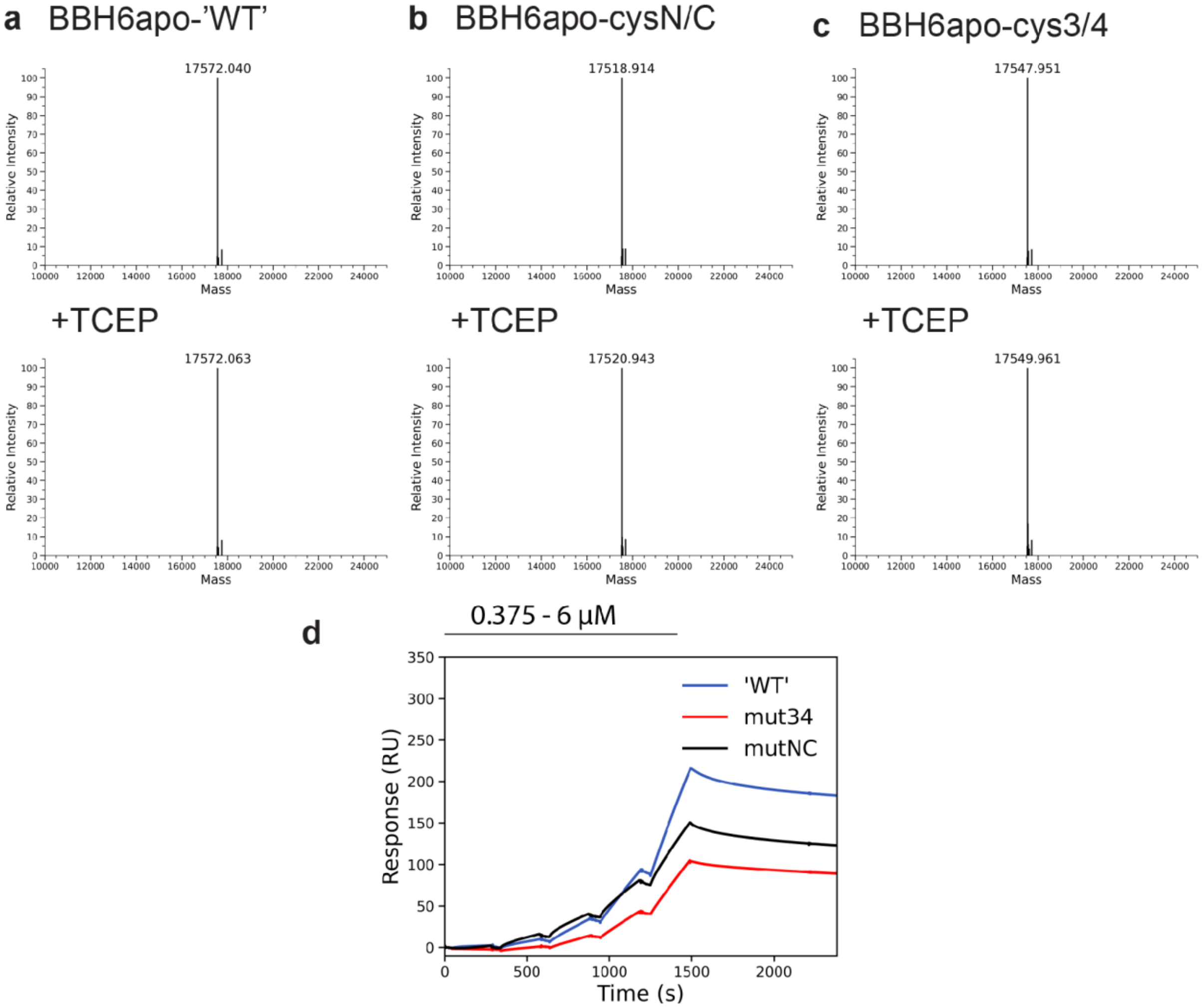


**Supplementary figure 9 | Characterization of disulfide-crosslinked $BBH6^{apo}$ variants.**

***a–c,*** *Intact-protein mass spectra of parental $BBH6^{apo}$ (WT; **a**), the N/C-terminal strand-crosslinked variant (**b**) and the strand 3/4-crosslinked variant (**c**), before (top) and after (bottom) reduction with TCEP. The mass shifts upon reduction confirm disulfide bond formation in the engineered variants.*
***d,*** *SPR sensorgrams of parental $BBH6^{apo}$ (WT) and its disulfide-crosslinked variants (mut34 and mutNC) binding to immobilized sumoH6 over an analyte concentration range of 0.375–6 µM. Both crosslinked variants retain peptide-binding activity.*

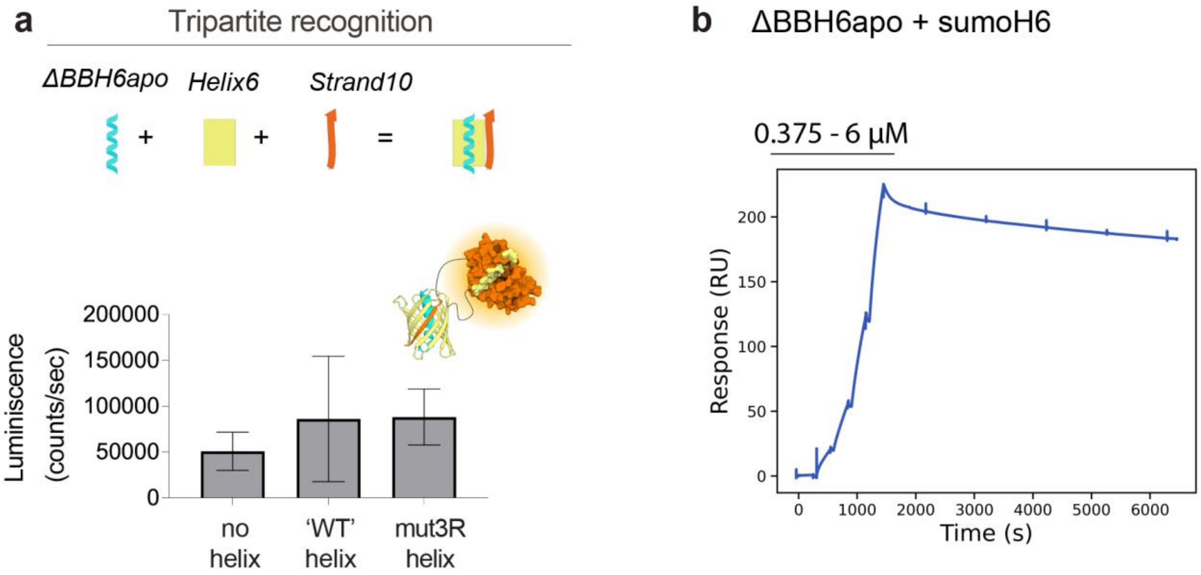



**Supplementary figure 10 | Independent recognition of strand 10 and H6 by $\Delta BBH6^{apo}$.**

***a,*** *Bipartite split NanoLuc complementation assay assessing the interaction between $\Delta BBH6^{apo}$ and strand 10 in the absence of H6 or in the presence of the parental H6 peptide (WT) or its triple-arginine mutant (mut3R). Luminescence is observed under all three conditions, suggesting that strand complementation does not require H6 binding.*

***b,*** *SPR sensorgram of $\Delta BBH6^{apo}$ binding to immobilized sumoH6 in the absence of strand 10 over an analyte concentration range of 0.375–6 µM.*

*Schematics were created with BioRender.com.*
